# Light history and night-to-night variability in human melatonin suppression

**DOI:** 10.64898/2026.12.07.771933

**Authors:** Letizia Woerrlein, Bilge Kobas, Johannes Zauner, Siobhan Rockcastle, Manuel Spitschan

**Author notes:** Senior authors (Siobhan Rockcastle, Manuel Spitschan). Lead contact and correspondence: Manuel Spitschan. **Author contact details:** Letizia Woerrlein,; Bilge Kobas,; Johannes Zauner,; Siobhan Rockcastle,; Manuel Spitschan,. **Ethics and registration:** Technical University of Munich Ethics Committee, 2025-164-S-SB; written informed consent. ISRCTN38107747.

## Abstract

Light-induced melatonin suppression provides a functional test of the pathway linking retinal light detection to pineal hormone secretion. Does light on one evening change that response on a later evening? Nine adults completed 10–13 consecutive evenings. We used a *de Bruijn* sequence to test for carryover across all four transitions: dim→dim, dim→bright, bright→dim and bright→bright. The design covered all eight three-evening sequences (dim→dim→dim, dim→dim→bright, dim→bright→dim, …), with the test evening last. In eight participants contributing 67 evenings, bright light reduced the sampled salivary melatonin area under the curve by 71.5% (95% confidence interval, 58.3 to 80.5%). Prior bright light did not clearly shift melatonin levels. Exploratory analyses suggested weaker suppression two evenings after bright light, but the evidence for carryover was not robust to model specification or participant inclusion. The response appears predominantly acute, suggesting that shorter washouts could make repeated tests of melatonin suppression more efficient.

Trial registration: ISRCTN registry, ISRCTN38107747 (retrospectively registered).

## Introduction

Evening light suppresses pineal melatonin in a dose-dependent manner^1^. Ordinary room light can suppress melatonin, but the light level needed for a given response varies widely from person to person^2^. Spectrum also matters: short-wavelength light is particularly effective^3,4^, and across a range of laboratory stimuli, melanopic illuminance predicts suppression better than photopic illuminance^5^. Two lights matched in color and luminance can therefore produce different degrees of melatonin suppression if they differ in melanopsin stimulation^6^.

Light can suppress melatonin even in some people who have lost conscious light perception^7,8^. Retinal signals reach the suprachiasmatic nucleus through the retinohypothalamic tract and regulate pineal secretion through a multisynaptic pathway^7^. Melatonin suppression thus provides a functional test of this neuroendocrine pathway. When tests are repeated in the same individual, however, the response may depend on the preceding exposure as well as the current one.

Light history can alter the response to the same test light. After several days in dimmer light, suppression is greater than after several days in brighter light^9–11^. Even within a single night, the same light can suppress melatonin more strongly after darkness than after dim light^12^. Does a single bright evening also change the response one or two evenings later? A later rise in melatonin could lower concentrations under *both* dim and bright light. A change in sensitivity to the new stimulus would instead alter the *contrast* between those conditions.

We used a *de Bruijn* sequence to distinguish these possibilities^13^. We compared each participant’s response to bright versus dim light while holding the lighting on the previous two evenings constant. Those evenings could both be dim, both be bright, or be one of each in either order. Repeated saliva samples traced the melatonin rise before, during and after exposure. Repeated dim evenings also allowed us to compare the timing of onset after a bright versus a dim evening, free of acute suppression by a new bright stimulus. We measured sleepiness, vigilance, temperature and glucose alongside melatonin, and recorded personal light exposure outside the laboratory.

## Materials and methods

### Participants and setting

Twenty-four adults were screened; 12 were eligible, two withdrew before enrollment, and ten enrolled. One participant withdrew because of an illness unrelated to study participation; nine completed the study. Recruitment was resource-limited; the April protocol had targeted 16 participants. The Technical University of Munich Ethics Committee approved the protocol on 7 May 2025 (2025-164-S-SB). We conducted the study in accordance with the Declaration of Helsinki. All participants provided written informed consent before participation.

Healthy adults aged 18–40 years with normal or corrected vision and normal colour vision were eligible. The nine completers were aged 21–32 years; six were female. The study was not powered to test differences by sex. The experiment took place at the TUM SenseLab in Munich. The registry describes a randomized crossover, but our records document cohort-level counterbalancing and do not establish individual random assignment. The lighting condition was not masked.

### Evening light and saliva collection

Two ambulatory weeks bracketed the laboratory visits. We assigned cohorts to one of two binary, order-three *de Bruijn* schedules^13^. Ten consecutive evenings can cover all eight three-evening sequences. The April protocol specified nine evenings and two-hour exposures; the implemented schedule specified ten and 90 minutes. Repeated visits after lighting errors extended some schedules to 11 or 13 evenings. We did not bridge failed exposures or join the ends of schedules. Participants shared 43 valid room-evenings (Figure 1; Table S3).

**Figure 1.**
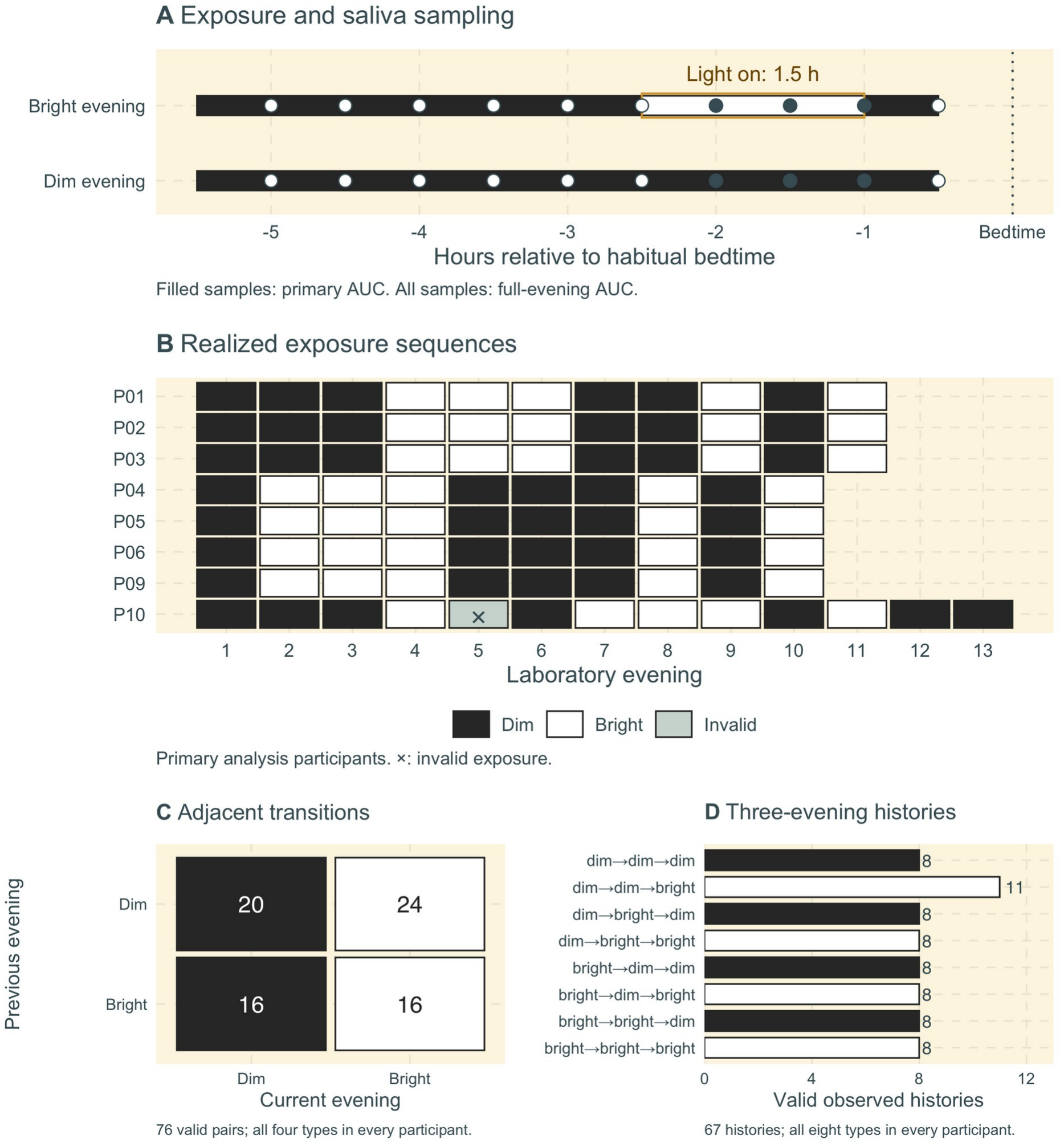
Light exposure, sampling and sequence coverage. A, Circles mark saliva collections; filled circles mark the three samples used for intervention AUC. B, Observed schedules for the eight participants in the main melatonin analysis (dark gray, dim; white, bright; ×, invalid exposure). C, Counts by previous and current evening. D, Three-evening sequences read from left to right, with the test evening last. Each participant experienced all four transitions and all eight sequences. Counts exclude sequences spanning the invalid exposure.

Participants arrived 6.5 hours before habitual bedtime for a standardized meal and entered the chamber an hour later. On dim evenings the chamber remained dim for five hours. On bright evenings three dim hours were followed by 90 minutes of bright light and 30 minutes of dim recovery. We measured illuminance in the plane of the eyes at the participants’ seating positions: 8.3–10.9 photopic lx under dim light and 796–886 lx under bright light (targets: 10 and 1,000 lx). The highest dim reading was just above the recommended 10-lx ceiling for dim-light phase assessment^14^. Figure S21 shows the spectral irradiance in each illuminance range. Table S5 distinguishes chamber measurements from personal measurements at the neck. Figure S2 shows chamber temperature, humidity and air quality throughout dim and bright evenings.

We collected saliva every 30 minutes from five hours to half an hour before habitual bedtime. Participants held cotton swabs in the mouth for three to five minutes. We centrifuged the samples for three minutes at 3,000 rpm and stored them at −18°C. NovoLytiX GmbH (Switzerland) measured salivary melatonin using the MLTN-96 ELISA. Its detection limit is 0.5 pg/mL and its typical quantification range is 0.5–50 pg/mL; reported mean intra-assay and inter-assay precision are 7.8% and 10.0%, respectively^15^. The laboratory reported numerical values below the detection limit for 58 of the 201 concentrations in the main AUC models. We retained those values and repeated the analysis treating them as intervals (Table S4).

### Statistical analysis

We used R (RRID:SCR_001905) for all statistical analyses.

We used a post hoc criterion for the main melatonin analysis: at least one complete dim evening had to reach 2.3 pg/mL, the onset algorithm’s search level, not an assay limit. The criterion did not apply to sleepiness or other nonmelatonin outcomes.

We calculated melatonin AUC (pg·h/mL) from samples 7–9 using the trapezoidal rule and the recorded sampling times. These three samples spanned a median of 60 minutes (range 56–66) within and around the end of the scheduled 90-minute exposure. The last sample was scheduled at lights-off; on 32 of 35 bright evenings in the main models its recorded time was later, by up to eight minutes. We did not extrapolate missing data.

We fitted gamma mixed models with a log link and a participant random intercept^16^. All models used the same evenings with two known preceding conditions. We estimated acute suppression as 100 × (1 − exp[bright coefficient]). We then added the preceding condition, followed by the condition two evenings earlier. For the main comparison we included linear visit number throughout: prior light was not balanced across visits, and omitting visit from only the lag models would give the acute and carryover estimates different adjustments. Table S3 retains the original specifications, which included visit only in the acute model. Carryover and day-to-day variation were protocol objectives; the protocol proposed a condition-by-time concentration analysis and a covariate for preceding personal light. The AUC, lag, interaction and evening-pair analyses, and the sensitivity checks reported here, were developed subsequently.

To test for a change in suppression itself, we fitted a model with a separate interaction between current light and each prior evening’s light. We retained all three light main effects, linear visit and the participant intercept. We compared it with the additive model on the identical 67 evenings using a two-degree-of-freedom likelihood-ratio test. Exponentiated interaction coefficients express how the current bright-to-dim AUC ratio changes after a bright rather than a dim evening. The predictors are prior assigned exposures, not prior measured suppression percentages.

We estimated melatonin onset from the fitted change point in the dlmoR hockey-stick model^17^. The 2.3-pg/mL level guided the search; it did not define onset. We compared estimable dim-evening onsets after bright versus dim evenings in the same participant. This is a timing contrast, not a phase shift between two dim baselines. Sleepiness was rated on the nine-point Karolinska Sleepiness Scale (KSS)^18^. Models of onset, timepoint and phase contrasts included participant fixed effects and linear visit, with participant-clustered CR2 intervals^19^.

We used LightLogR^20^ to count hours at or above 250 lx melanopic equivalent daylight illuminance (EDI) between waking and laboratory arrival on days with at least 80% coverage. This threshold is defined for light at the eye^21^; we measured at the neck. We related daytime exposure to bright-evening suppression, adjusting for person-mean light and visit, and compared its association with observed log AUC under dim and bright light. Daytime exposure was not assigned.

We calculated suppression as 100 × (1 − bright AUC / dim AUC). For each of 20,000 selections, we sampled one observed pair per participant and averaged their percentages, retaining negative values. The middle 95% describes sensitivity to evening choice, not population uncertainty.

### Trial registration

The study is registered as ISRCTN38107747. The register lists salivary melatonin concentrations as the primary outcome and sleepiness, vigilance, temperatures and glucose as secondary outcomes. First enrollment was on 12 May 2025; the record was submitted on 20 June and registered on 30 June 2025.

### Declaration of generative AI and AI-assisted technologies

Claude (Anthropic) assisted with drafting and revision. The authors used ChatGPT/Codex (OpenAI) to revise the manuscript. Both tools also assisted with developing analysis and figure-generation code. We calculated the numerical results in R from study records. The authors are responsible for the analyses, interpretation and final text.

## Results

### *de Bruijn* sequences to examine carryover effects

We arranged dim and bright evenings in *de Bruijn* sequences so that we could compare the response to bright versus dim light after the same preceding exposures. Nine healthy adults (age 21–32 years, mean 25.6, SD 3.8; 6 female) attended in four cohorts grouped by usual bedtime. Every evening began in dim light. The chamber either remained dim or switched to bright light for 90 minutes, starting 2.5 hours before habitual bedtime. We collected ten saliva samples at half-hour intervals (Figure 1A).

The schedules called for ten consecutive evenings. Lighting errors required repeat evenings in two cohorts, extending their schedules to 11 and 13 evenings (Figure 1B). We did not count transitions across the invalid exposure. Each of the eight participants who met the post hoc dim-reference criterion (Figure S1) nevertheless experienced all four transitions from one evening to the next and all eight three-evening sequences (Figure 1C,D). In total, we observed 76 valid transitions and 67 valid three-evening sequences. Three participants experienced dim–dim–bright twice; every other three-evening sequence occurred once per participant. The eight participants contributed 850 melatonin measurements across 45 dim and 40 bright evenings.

### Bright light attenuated the evening rise in melatonin

Under dim light, mean salivary melatonin rose from 1.5 pg/mL at the scheduled start of exposure to 7.9 pg/mL 90 minutes later (Figure 2). The profiles were similar before lights-on. Bright light attenuated the rise: concentrations differed from dim light at 60 and 90 minutes, and remained lower 30 minutes after lights-off (adjusted *p* values 0.028, 0.020, 0.028, respectively, across ten timepoints).

**Figure 2.**
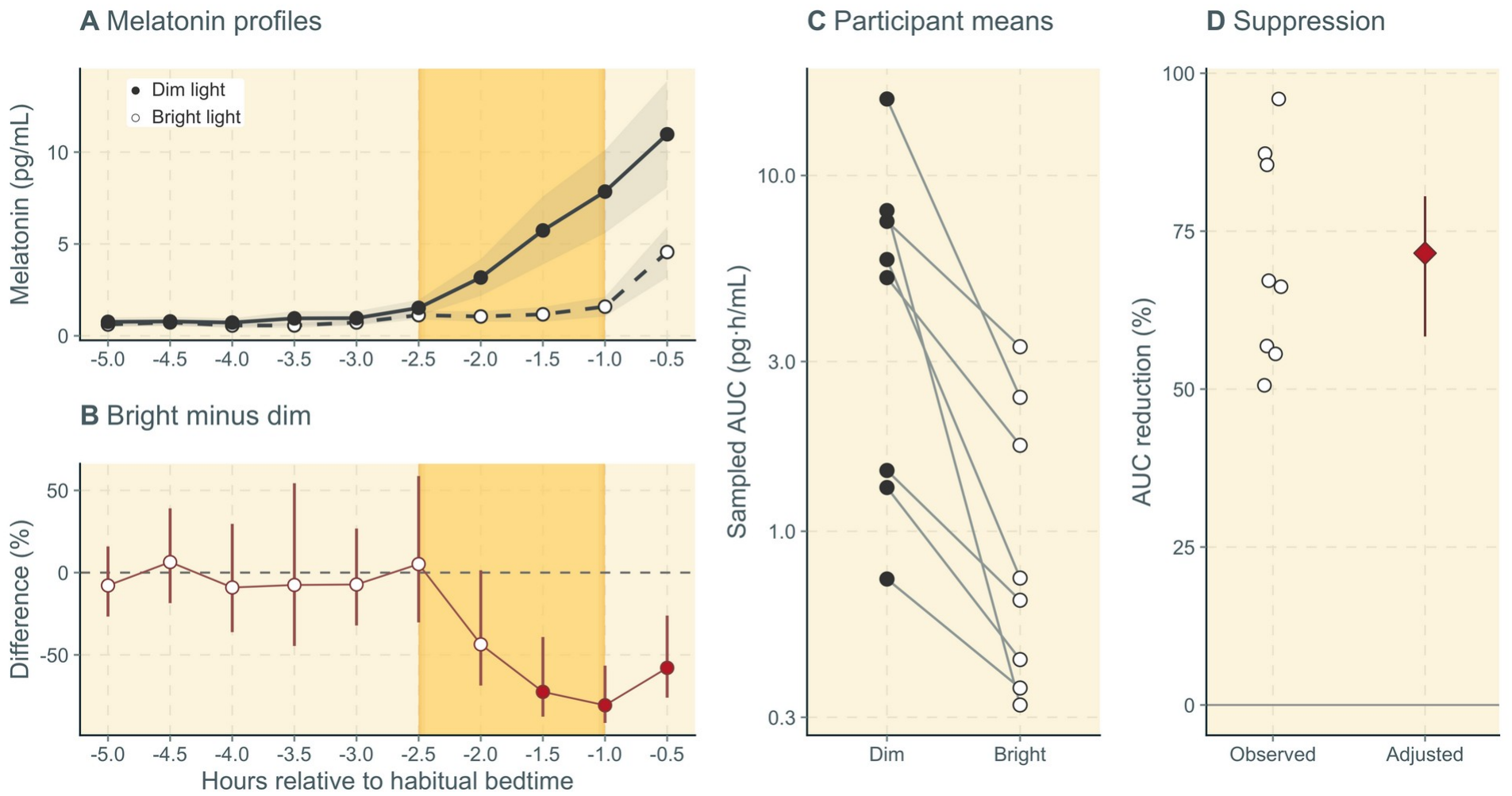
Acute melatonin suppression. A, Participant-weighted means and SEM in dim and bright light. Gold marks the scheduled bright interval. B, Adjusted percentage differences in concentration + 0.1 pg/mL, with nominal CR2 95% CIs; saturated red marks BH-adjusted p < 0.05 across ten samples. C, Paired condition means for each participant. D, Individual reductions from condition means and the gamma-model estimate with its 95% CI.

Across the three samples scheduled from 30 minutes after lights-on to lights-off, the area under the concentration curve (AUC) was 71.5% lower in bright than in dim light (95% CI 58.3 to 80.5%; 67 evenings with both preceding exposures known). Including all nine completers gave a similar estimate (68.5%, 95% CI 55.1 to 78.0%). Treating low concentrations as intervals rather than exact values gave 70.6% suppression (95% CI 57.7–79.6%; Table S4).

### Prior light and the response to a new exposure

Each participant experienced all eight sequences, but not at the same visit numbers. The mean visit number was 6.47 after a bright evening and 7.43 after a dim evening. We therefore accounted for visit number when estimating carryover. At a given visit and current light level, melatonin AUC was similar after a bright or dim preceding evening (ratio 0.95, 95% CI 0.66 to 1.38). The corresponding ratio for light two evenings earlier was 0.90 (0.62 to 1.32) after accounting for the intervening evening (Figure 3A).

**Figure 3.**
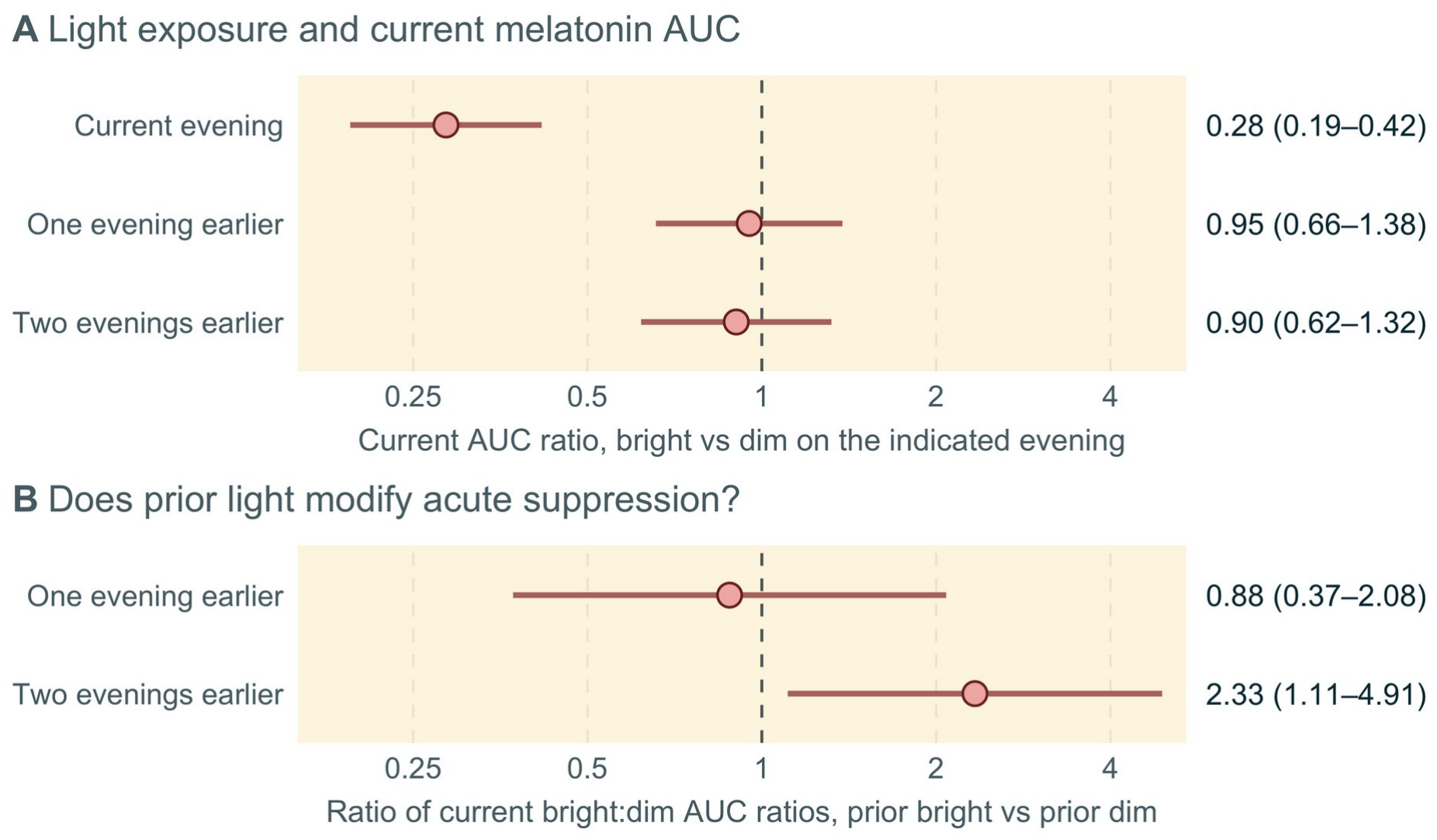
Did earlier bright light change melatonin levels or the response to a new exposure? A, Current and prior bright-versus-dim AUC ratios. The one-lag effect holds current light constant; the two-lag effect also holds the intervening evening constant. B, Multipliers of the current bright-to-dim AUC ratio holding the other lag constant. Values above one mean weaker suppression. All models adjust for linear visit with a participant intercept, on the same 67 evenings from eight participants. Intervals are nominal 95% Wald CIs. Table S3 compares the original and sensitivity models.

The effect of the new light exposure showed a different pattern (Figure 3B). The current bright-to-dim AUC ratio was 0.88 times as large after bright rather than dim light the evening before (95% CI 0.37 to 2.08), but 2.33 times as large after bright light two evenings earlier (1.11 to 4.91). A larger ratio means weaker suppression, not a percentage-point change. The joint test of both interactions gave χ² = 4.82 (2 df, *p* = 0.090). Including all nine completers strengthened the two-evening estimate to 2.60 [1.30, 5.20] (joint *p* = 0.028). Allowing participants attending the same room-evening to share a random effect gave similar two-evening estimates but wider intervals: 2.31 [1.06, 5.06] in eight and 2.54 [1.20, 5.38] in nine (joint *p* = 0.146 and 0.084; Table S3).

### Did a bright evening delay the next dim-light melatonin onset?

On dim evenings, the rise in melatonin could be observed without the suppressive effect of a new bright exposure. Across all nine completers, dim-light melatonin onset (DLMO) was estimable on 14 of 18 evenings after bright light and 19 of 22 after dim light. Each of the 8 participants with an estimable onset contributed both transitions (Figure S3).

After adjustment for visit number, onset was 14 minutes later after a bright than after a dim evening (95% CI -0.6 to 28.9 minutes; *p* = 0.057). Allowing each participant a separate trend across visits gave an 11-minute delay (95% CI -3.3 to 25.7). The direction was consistent with a modest delay in the melatonin rise; the intervals also included no change.

### Participants felt less sleepy after the bright exposure

Sleepiness ratings in the nine completers were similar before lights-on and diverged late in the exposure (Figure 4). Across the three ratings during exposure the adjusted bright-minus-dim difference was -0.92 points on the nine-point Karolinska Sleepiness Scale (nominal 95% CI -1.57 to -0.26; adjusted *p* = 0.054 across 18 phase contrasts). Participants still felt less sleepy after the room returned to dim light (-0.85 points, 95% CI -1.17 to -0.52; adjusted *p* = 0.006). Core temperature, the distal–proximal skin temperature gradient and interstitial glucose showed no intervention difference that met the same multiplicity criterion (Figure 5; Figure S19).

**Figure 4.**
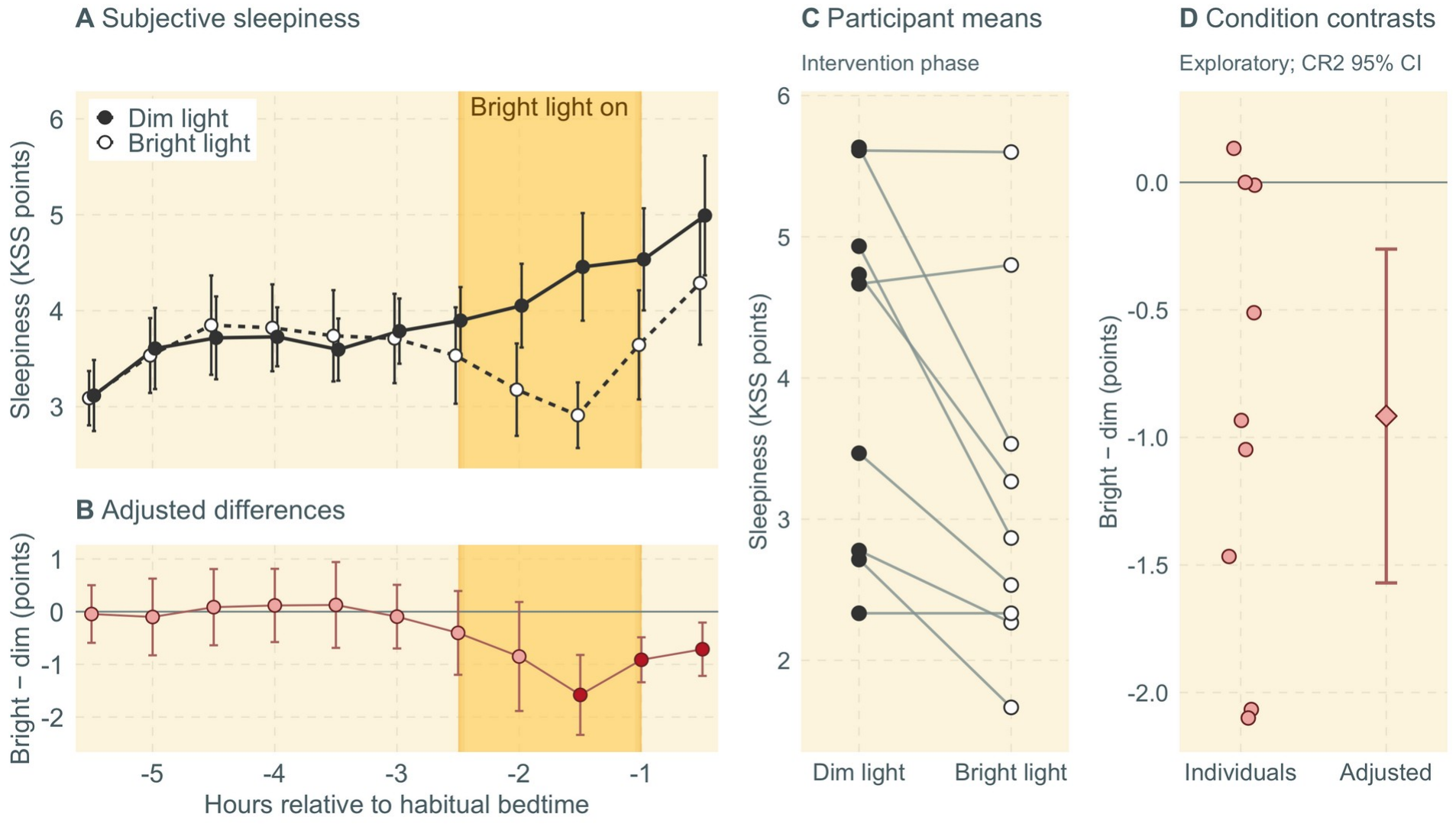
Sleepiness diverged late in the bright exposure. A, Participant-weighted KSS means and SEM; lines join scheduled ratings, not continuous observations. B, Adjusted timepoint differences with CR2 95% CIs. C, Participant means for intervention ratings 7–9. D, Individual bright-minus-dim differences and the adjusted intervention contrast. Saturated red marks BH-adjusted p < 0.05 within the eleven timepoint or eighteen phase tests, respectively.

**Figure 5.**
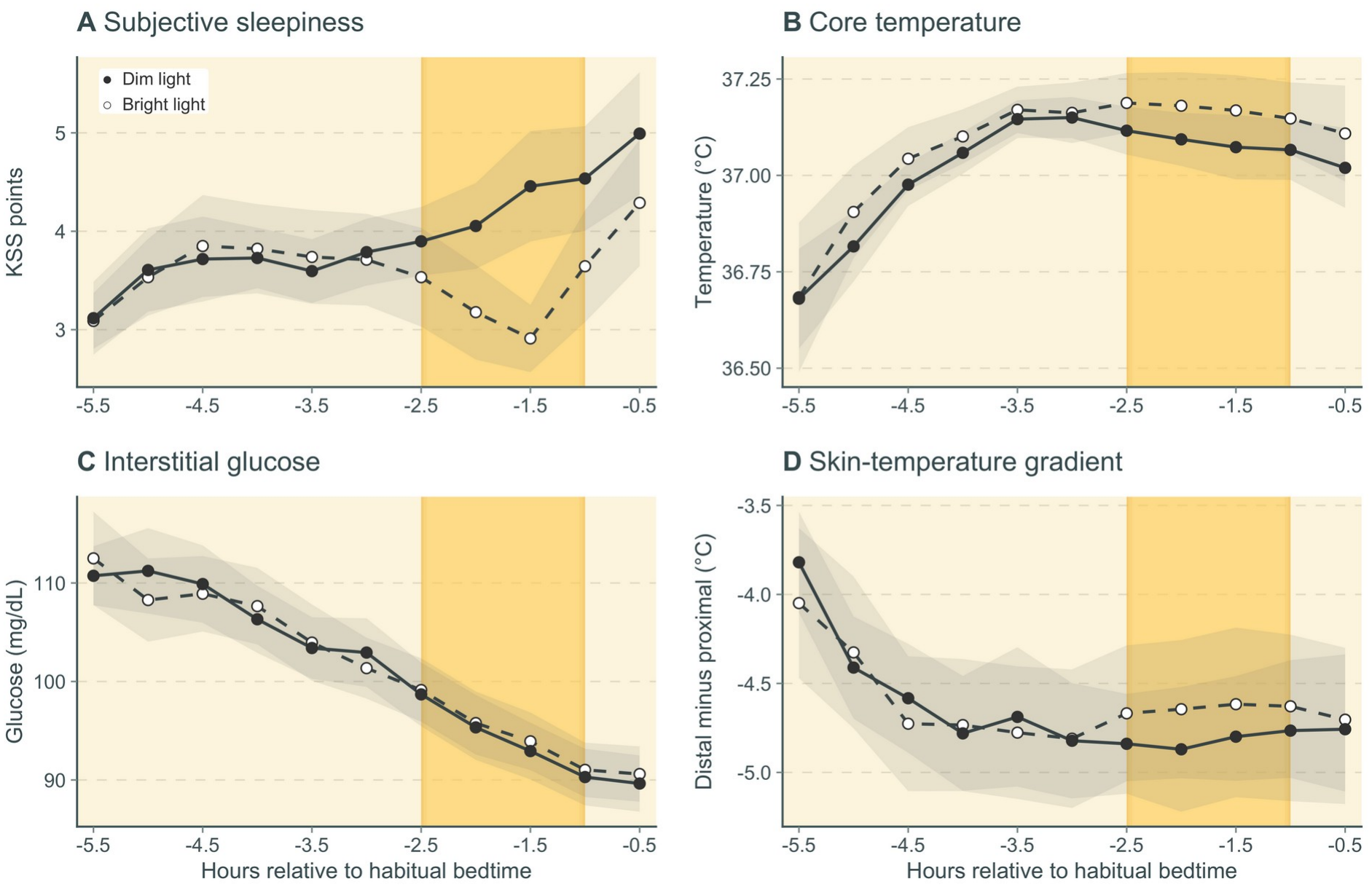
Subjective and physiological responses in all nine completers. A, Subjective sleepiness (KSS); B, core temperature; C, interstitial glucose; D, distal–proximal skin temperature gradient. Lines and ribbons or bars show participant-weighted means and SEM on dim and bright evenings. Continuous recordings are aggregated in half-hour bins; lines joining discrete KSS ratings are a visual guide. Gold marks the scheduled bright exposure; Figure S19 gives the adjusted timepoint contrasts.

### Daytime light and evening melatonin

The assigned evening sequence captured only part of each person’s light history. Wearable records let us compare days on which the same participant had spent more or less time in bright light before coming to the laboratory. Among six participants with both wearable records and an adequate dim reference, each additional hour at or above 250 lx melanopic equivalent daylight illuminance (EDI) was associated with 6.8 percentage points less calculated suppression across 30 bright evenings (slope 95% CI -12.1 to -1.5; adjusted *p* = 0.036 across 15 tests; Figure 6). Including the seventh participant with light records gave -5.4 points/hour (95% CI -12.5 to 1.7; adjusted *p* = 0.203). Allowing the six participants to have different slopes also widened the interval across zero (-14.3 to 1.1 points/hour).

**Figure 6.**
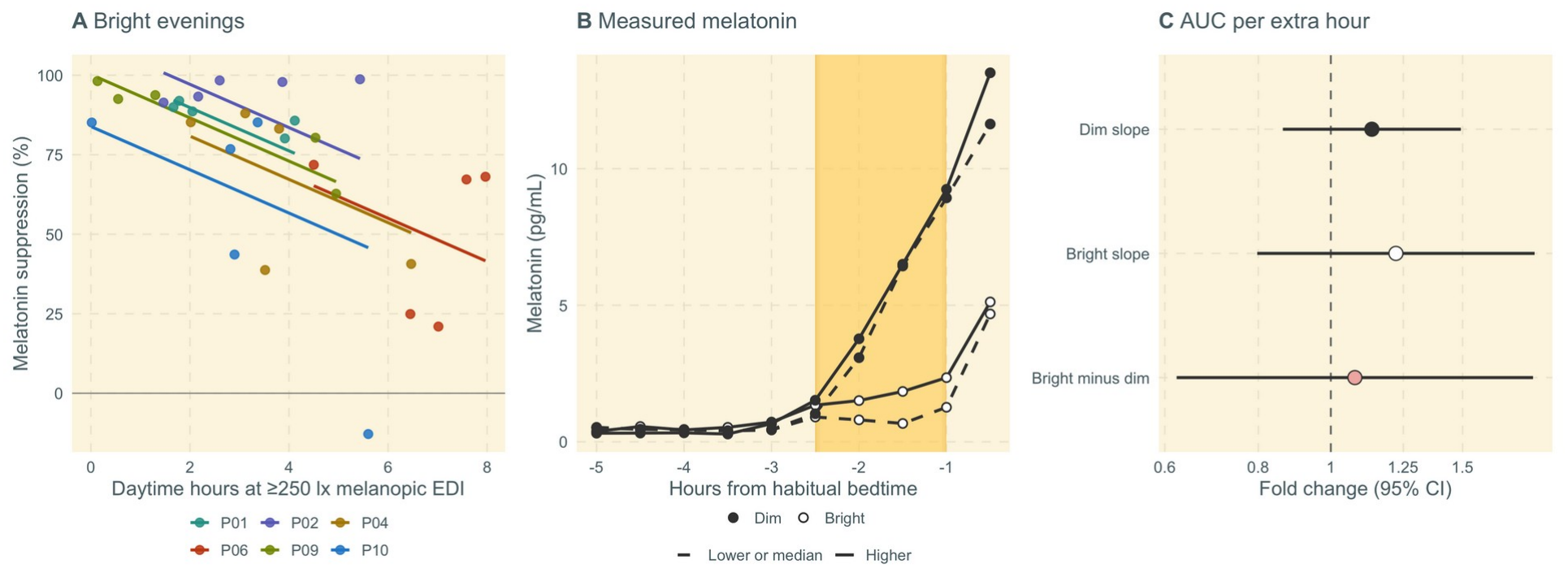
Daytime exposure and evening melatonin. Six reference-qualified participants contributed 30 bright and 34 dim evenings. A, Observed bright-evening suppression (30 evenings) and participant-conditional lines with a common within-person slope. B, Participant-weighted concentration profiles grouped by daytime exposure within participant and evening condition. C, Fold changes in directly observed AUC per additional hour at or above 250 lx melanopic EDI, with nominal CR2 95% CIs. The final contrast compares the two slopes. Daytime exposure was observed, not assigned.

That percentage uses a fixed dim reference for each person. To see which part of the evening profile tracked daytime light, we looked directly at AUC in the six reference-qualified participants with daytime light records on 64 bright *and* dim evenings. The estimated slopes were positive in both conditions. The bright-minus-dim slope difference was 0.07 log-AUC units/hour (95% CI -0.47 to 0.62). Brighter days were associated with a smaller calculated suppression percentage in the common-slope analysis, but the profiles did not distinguish a weaker response to evening light from higher evening melatonin under both conditions.

### A single pair of evenings gave a variable suppression estimate

Evenings under the same lighting condition differed within a participant. The median within-person coefficient of variation for sampled intervention AUC was 58.3% in dim light and 79.4% in bright light. The corresponding session-adjusted intraclass correlations of log AUC were 0.71 and 0.53. Participants differed in their usual melatonin levels, particularly in dim light, but one evening was an imperfect guide to any one person’s usual response.

Using each participant’s mean dim and mean bright AUC, all eight showed suppression (range 50.6%–95.9%; mean 70.6%). Restricting each participant to a single dim reference and a single bright exposure gave a different picture. Across participants, there were 225 possible within-person pairs. Drawing one pair per person gave a median group estimate of 51.6%; the middle 95% of selections ranged from -51.5% to 81.8% (Figure 7). In 14.6% of selections the group estimate was negative: a small dim reference gave one or more participants a large bright-to-dim ratio. Using all ten evening samples instead narrowed the middle 95% to 22.3%–68.1%, but that comparison includes samples taken before the conditions diverged and after bright exposure ended. The most negative single pair (−699.7%) came from a dim evening with three readings of 0.1 pg/mL. Its magnitude is not well determined by the assay (Table S4).

**Figure 7.**
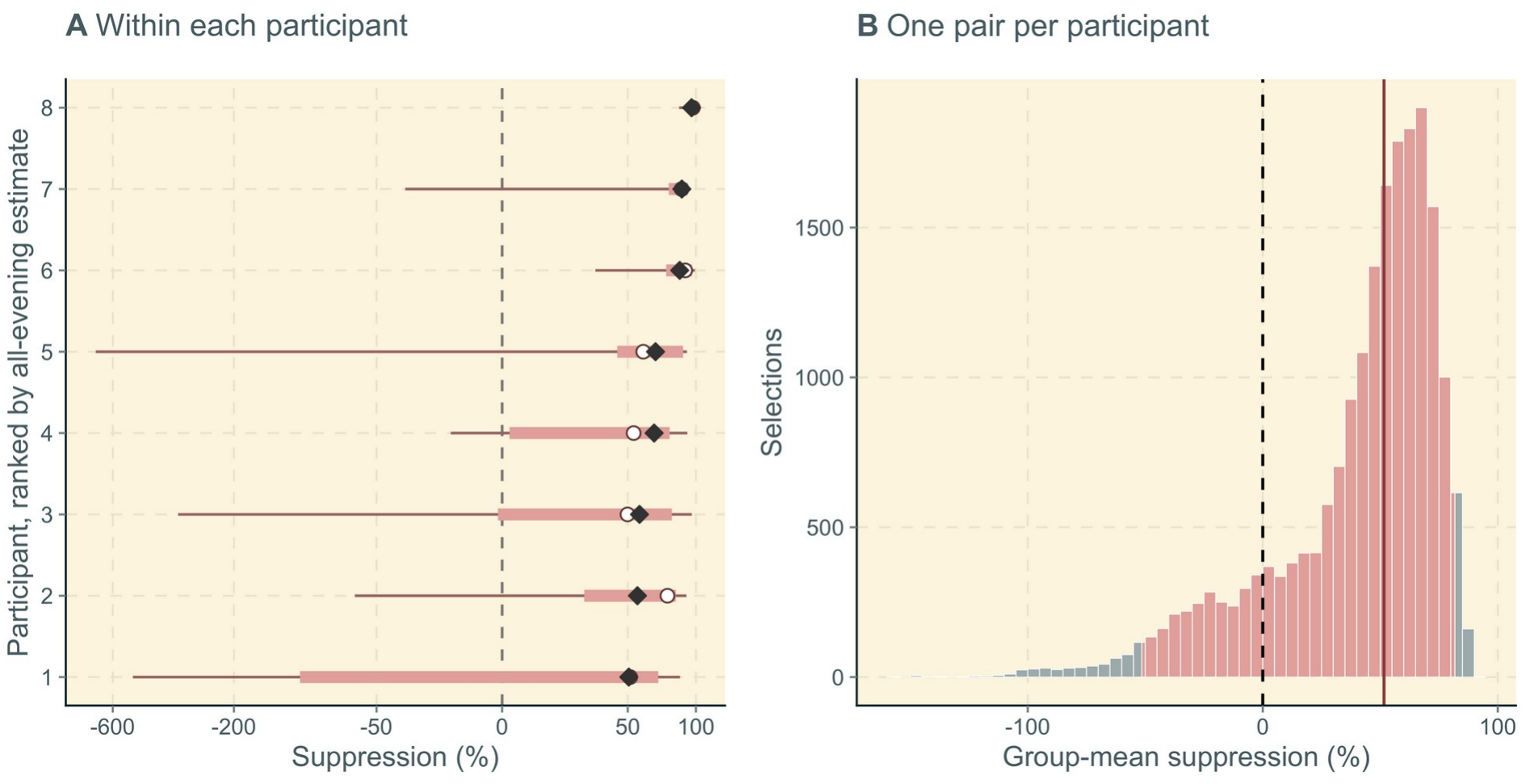
Sensitivity to evening choice. A, All within-person dim-by-bright pairings: thin line, observed range; thick line, interquartile range; circle, median; diamond, result from the two condition means. B, Mean suppression across eight participants when one pair per person is selected. Salmon marks the central 95% of 20,000 selections. The dashed line marks zero. The distribution is not a population confidence interval.

## Discussion

Bright room light reduced the area under the rising melatonin curve by 71.5% during the sampled interval. A bright evening did not clearly shift melatonin levels one or two days later. The response to a new exposure was less straightforward: the contrast between bright and dim light was smaller when the evening two days earlier had been bright. This pattern persisted across the visit-adjusted models, but the joint evidence for carryover varied with participant inclusion and shared room conditions. On dim reference evenings, onset was an estimated 14 minutes later after bright light the night before, with an interval that included no difference. That timing contrast and the change in suppression two evenings later are distinct findings.

This distinction matters for the use of melatonin suppression as a neuroendocrine test. A positive response shows that light reaching the eye can influence pineal output through the retinohypothalamic pathway^7,8^. But a lower concentration during a light test need not mean greater suppression. In adolescents, melatonin during an evening light exposure was lower after a bright afternoon and early evening than after a dim one^22^. Without a dim reference for the later exposure, that difference could reflect a later melatonin rise, stronger suppression, or both. In our experiment, participants returned to their usual daytime environments between visits, and we could compare bright and dim test evenings after the same lighting conditions on the previous two evenings.

Personal light exposure does not consistently predict how strongly evening light suppresses melatonin. Among indoor and outdoor workers, higher mean 24-hour light exposure over two weeks was associated with less suppression^23^. More time above 100 lx between waking and a laboratory visit, by contrast, was associated with earlier dim-light melatonin onset but not with suppression^24^. In our participants, calculated suppression was smaller after days with more time in bright light. Yet melatonin AUC tended to increase with daytime light on both dim and bright evenings. The smaller percentage therefore need not reflect a weaker response to the laboratory stimulus.

Carryover and repeatability pose different experimental problems. All eight participants showed suppression when their evenings were averaged. Selecting just one bright and one dim evening per person, however, gave widely different estimates: a dim evening with little melatonin in the sampling window produces a small denominator. Even a week apart, suppression percentages can vary substantially within individuals while the group mean remains similar^25^. Repeating the dim reference samples this night-to-night variation. Counterbalancing the order tests whether previous light contributes to it.

Melatonin suppression protocols range from testing on consecutive nights^3^ to specifying minimum intervals of five days^24^ or one week^4,6^. Here, bright light strongly suppressed melatonin during exposure, with no consistent evidence that this response persisted across the next two evenings. For comparable stimuli, shorter washouts could reduce the time needed to obtain repeated measurements. Consecutive visits would then serve as tests rather than waiting periods, with dim and bright evenings counterbalanced so that any residual carryover can be estimated. We did not compare washout lengths or test persistence beyond two evenings.

### Limitations of the study

We tested only two light levels: a dim reference and one 90-minute bright exposure. Bright light clearly suppressed melatonin, but we did not test a brighter stimulus to establish whether suppression had reached a plateau. If our stimulus lay near saturation, a change in light sensitivity could have produced little change in suppression at that level. We therefore cannot tell whether carryover would be larger or smaller at intermediate light levels.

Each participant experienced all eight sequences, but participants attending together shared the same exposure. Only 33 distinct room-evenings contributed to the carryover analysis. The interval for the preceding-evening AUC ratio allowed melatonin levels roughly one third lower or higher; estimates of changes in suppression were less precise. The dim-reference restriction and interaction analyses were post hoc. Low assay values particularly affect estimates based on a single dim evening (Table S4). We studied healthy young adults in an unmasked room that was slightly warmer on bright evenings even before lights-on (Figure S2). Sampling ended 30 minutes before habitual bedtime, so we measured the evening rise, not overnight secretion or resetting of circadian phase^26^.

## Conclusion

Repeated exposure to bright room light produced a strong acute suppression of melatonin. Across the next two evenings, effects on melatonin levels were small relative to the acute response and estimates of carryover in suppression were imprecise. The design makes it possible to measure the acute response on successive evenings while testing, rather than assuming, what carries over.

## Data availability

The [public study repository](https://github.com/tscnlab/WoerrleinEtAl_bioRxiv_2026) provides the participant-level source measurements used in this study, the laboratory exposure schedule and the chamber spectra (CC BY 4.0). Study codes link observations across visits and instruments. The analysis code (GPL-3.0-only) documents which records enter each calculation. The carryover notebook starts with the reported concentrations and actual collection times, calculates evening AUCs and exposure histories, and refits the models. The repository README identifies analyses verified from the released files. Screening records, participant identities, free-text responses and the linkage key are not distributed.

## Acknowledgments and funding

We thank the participants for the weeks they devoted to the study. The laboratory study received institutional support from the TUM Institute for Advanced Study (Focus Group Human-Centric Building Performance), the TUM Chair of Building Technology and Climate Responsive Design, and the Max Planck Society. The Max Planck Society supports Manuel Spitschan through its Max Planck Research Group Translational Sensory and Circadian Neuroscience.

Development of LightLogR, used here to analyse daytime light exposure, was supported by the MeLiDos project (22NRM05), Wellcome through the HELIOS-BD award (226787/Z/22/Z; Manuel Spitschan, co-grantholder), and the Global Light Exposure Engine (GLEE), which received an unrestricted gift from Reality Labs Research, a division of Meta. MeLiDos received funding from the European Partnership on Metrology, co-financed by the European Union’s Horizon Europe Research and Innovation Programme and the Participating States.

## Author contributions

### CRediT (Contributor Roles Taxonomy)

Letizia Woerrlein: Investigation, Data curation, Formal analysis, Methodology, Software, Validation, Visualization, Writing – original draft, Writing – review & editing. Bilge Kobas: Investigation (data collection), Resources. Johannes Zauner: Resources, Validation, Writing – review & editing. Siobhan Rockcastle: Software, Resources, Funding acquisition, Project administration, Writing – review & editing. Manuel Spitschan: Conceptualization, Methodology, Formal analysis, Supervision, Resources, Funding acquisition, Project administration, Writing – original draft, Writing – review & editing.

