## Supporting Information for "Light history and night-to-night variability in human melatonin suppression"

The first three supplementary figures show the dim reference used to interpret suppression (Figure S1), the conditions in the chamber (Figure S2) and the timing of the melatonin rise (Figure S3). Figures S4–S19 give the other laboratory responses and the personal light and activity records. Figure S20 separates a trend across visits from the effect of the assigned sequence. Figure S21 shows the spectra of the laboratory lighting.

#### *Dim-evening melatonin profiles*

Across five complete dim evenings, P07’s highest measured salivary melatonin concentration was 1.60 pg/mL. On none did it reach 2.3 pg/mL, the level used in the onset algorithm’s search for a rise. Each of the other eight participants reached that level on at least four dim evenings. Figure S1 shows P07’s five profiles alongside the mean for the other eight. Sampling ended 30 minutes before habitual bedtime, so these measurements cannot distinguish a later rise from lower secretion. Only the main melatonin analysis used this post hoc restriction; P07’s nonmelatonin records were retained.

#### *Change across laboratory evenings*

**Session trend.** In the all-completer model, 5 of 75 evenings exceeded Cook’s distance of 4/75. Omitting them changed the fitted per-evening AUC ratio from 0.936 to 0.987 (95% CI 0.925 to 1.054). In the reference-qualified cohort, four of 67 evenings exceeded 4/67. Without them the per-evening ratio moved from 0.928 to 0.966 (95% CI 0.904–1.033), while adjusted acute suppression remained 77.5% (95% CI 67.4 to 84.4%; Figure S20). Thus the decline with session number was more sensitive to individual evenings than the acute response to light. The flagged evenings remain in the primary models.

#### *Experimental design and analysis details*

Two ambulatory weeks bracketed the laboratory phase. Cohorts followed schedules based on a binary, order-three *de Bruijn* sequence[1]. In a single run of ten evenings there are eight overlapping three-evening windows: evenings 1–3, 2–4 and so on through 8–10. An order-three *de Bruijn* schedule can represent a different combination in every window. The April protocol described nine laboratory evenings and two hours under the assigned lighting; the registry described the operational schedule of ten evenings and 90 minutes. Some lighting conditions were misspecified and required repeat evenings, a documented deviation. The realized schedules lasted 10–13 evenings. We counted only observed consecutive exposures, never joining the end of a schedule to its beginning or bridging an evening with a lighting-automation failure. Cohorts 1 and 4 followed schedule A; cohorts 2 and 3 followed schedule B. Among completers the groups were P01–P03, P04–P05, P06/P07/P09 and P10, respectively. Their visits occupied 44 distinct room dates, 43 with valid lighting. A room-evening was one cohort on one date, irrespective of how many participants attended. Table S3 reports the shared-room sensitivity.

We estimated melatonin onset with the dlmoR hockey-stick method[2]. The 2.3-pg/mL level guided the search for an ascending segment; onset was the fitted change point, not the threshold crossing. For the exploratory next-evening comparison, the outcome was onset in dim light relative to habitual bedtime. We compared bright→dim with dim→dim transitions within the same participant on consecutive calendar dates and visits. We required an estimable onset on the current dim evening and a known exposure the evening before. The contrast estimates a difference in next-evening timing, not a phase shift measured from two dim-light baselines.

Participants rated their sleepiness on the nine-point Karolinska Sleepiness Scale (KSS)[3]. For onset, timepoint and phase contrasts, we used participant fixed effects, linear session and participant-clustered CR2 intervals with Satterthwaite degrees of freedom[4]. We report a nominal $p$ value for the next-evening contrast. The supplement defines the test families.

We used LightLogR[5] to summarize the neck-worn ActLumus recordings between habitual waking and usual laboratory arrival. We included days with readings for at least 80% of those minutes. We tested whether day-to-day differences in time at or above 250 lx melanopic equivalent daylight illuminance (EDI) predicted bright-evening suppression relative to the person’s mean dim AUC. This cutoff corresponds to the recommended minimum daytime melanopic EDI at the eye for healthy adults[6]; the logger measured at the neck, not at the eye. The mixed model included person-mean exposure, session and a participant intercept. We also compared daytime-exposure slopes for directly observed log AUC under dim and bright conditions, allowing a separate intercept for each participant–condition combination. Daytime exposure was observed, not assigned.

To quantify sensitivity to the choice of evenings, we calculated each participant’s suppression as $100 \times (1 - \text{bright AUC} / \text{dim AUC})$, first using the condition means and then using a single pair of evenings. We kept negative values. In each of 20,000 selections we drew one observed pair per person with equal probability and averaged the participant percentages. The middle 95% describes sensitivity to evening choice, not population uncertainty.

### ***Additional methods and results***

#### Recruitment, protocol and measurements

The April 2025 protocol (v1.0.0, 28 April) planned 16 adults in groups. It proposed analysis of the time course of melatonin and considered preceding light exposures. The registry gives ten evenings and 90 minutes of bright exposure, rather than nine evenings and two hours as in the April document. Room records document two deviations: on 23 June 2025 the scheduled bright lights did not switch on (cohort 1, visit 8, recorded as dim); on 15 August they switched on an hour early (cohort 4, visit 5, invalid). That invalid visit interrupts rather than bridges the exposure history. The effective date and rationale for changing the planned nine visits and two-hour exposure to ten visits and 90 minutes are not recorded in the available protocol. Resource limitations, not a post hoc power calculation, determined the final sample.

Healthy adults aged 18–40 years were eligible. Screening included the Pittsburgh Sleep Quality Index[7], ten-item self-report Alcohol Use Disorders Identification Test[8], six-item ultra-short

Munich ChronoType Questionnaire[9] and 23 Light Exposure Behaviour Assessment items about the prior four weeks[10]. The available REDCap forms are in English. A daily log allowed entries on food, caffeine, alcohol and activity; those entries are not a complete exposure record. The study also used in-session surveys and a separate morning sleep diary.

The chamber contained twelve LEDVANCE luminaires. The pre-session meal supplied approximately 40% of estimated daily energy requirements, based on the Mifflin–St Jeor resting estimate and reported activity[11]. Screen settings and bathroom light precautions were standardized. Water was provided after saliva collection and removed before the next sample. The sampled intervention AUC comprises samples 7–9 (nominal times −2, −1.5 and −1 h relative to habitual bedtime); the whole-evening comparison uses all ten samples (−5 to −0.5 h). Condition-specific coefficients of variation are the SD divided by the mean within each participant; log-AUC intraclass correlations include a linear session term. Mean-of-ratios suppression, suppression from the primary model and one-pair selections are different estimators.

All participants in a cohort shared the same room sensors. We therefore counted each room-evening once (23 dim, 20 bright; Figure S2). Mean whole-evening dry-bulb air temperature was 28.3°C in dim light and 28.7°C in bright light. Globe temperature was measured separately. We show the arithmetic mean of the two as an approximation of operative temperature; it does not account for air speed or directly measure mean radiant temperature. The other panels show relative humidity, carbon dioxide concentration and the sensor’s unitless air-quality index. These observations describe the chamber conditions but do not separate the effects of heat and light.

### Onset, behavior and physiological responses

Across the 33 estimable dim-evening onsets, a doubling of the previous evening’s sampled intervention AUC corresponded to a -6.6-minute difference in next-evening onset (negative values indicate earlier onset; 95% CI -21.4 to 8.1; $p = 0.269$). This within-person analysis held the previous lighting condition and visit number constant; the measured AUC did not clearly predict the next onset.

The separate two-lag analysis required a second known prior evening and retained 29 estimable dim evenings. Holding the preceding evening’s light constant, onset was 45 minutes later after bright rather than dim light **two evenings earlier** under a common visit trend (95% CI 14 to 76 minutes; $p = 0.022$, adjusted across the two lags). Under participant-specific trends the estimate was 26 minutes (95% CI -17 to 68). This result is distinct from the direct next-evening comparison.

We retained measured concentrations if profiles were too low for the onset algorithm; only the onset itself remained missing. We checked the inputs and software version for 85 existing onset fits and fitted the remaining ten profiles using the same version and local time (Europe/Berlin). All 18 non-estimable bright profiles stayed below the 2.3-pg/mL search level. Under dim light, 7 of 9 non-estimable profiles stayed below it. A low concentration over this interval does not establish a low-secreting phenotype.

The nine-point KSS increases with sleepiness. For intervention contrasts we averaged ratings 7–9 for each session. Time-resolved comparisons retained all observed ratings; descriptive profiles averaged within session/time before averaging within participant. We controlled the false discovery rate (Benjamini–Hochberg) across eleven KSS timepoints, and separately across the 18 combinations of six outcomes and three phases. The endpoints were melatonin concentration, KSS, psychomotor vigilance, core temperature, distal–proximal skin temperature gradient and interstitial glucose; none was treated as an independent replication. A repeated questionnaire label was corrected against the original timestamps: the second entry fell at the next scheduled, otherwise missing occasion. An empty duplicate placeholder contained no measured response. Each participant-session now contributes at most one rating per occasion. The timepoint family for melatonin had ten samples and used log(concentration + 0.1); the constant was a transformation offset, not an asserted assay limit. The condition profiles and adjusted contrasts for core temperature, skin temperature gradient and glucose are shown in Figures S4–S6.

In the five-domain analysis of changes from pre-exposure to the intervention, positive affect increased more under bright light (difference 0.27 points, 95% CI 0.11 to 0.43; adjusted $p = 0.025$). Table S1 presents the other domains and all seven next-morning diary outcomes. The matching adjusted timepoint contrasts across outcomes are shown in Figure S19. None of the latter diary outcomes met the within-family 0.05 criterion. We calculated time in bed from reported entry and exit times.

### Personal light, sleep and activity

The following daytime analyses use all available contributors, including P07, unless explicitly labelled otherwise. Seven participants contributed 74 laboratory evenings (35 bright, 39 dim), compared with six participants and 64 evenings in Figure 6. In this seven-person directly observed AUC analysis we centered exposure separately within each person and evening condition. On the log scale, the difference between bright and dim slopes was 0.060 per additional hour above threshold (95% CI -0.476 to 0.595). On the raw AUC scale the analogous contrast was 0.27 pg·h/mL per additional hour. The analysis uses the same-person dimension of these observations; the profiles in Figure 6 are descriptive and show the six-person set. A secondary check of the conflicting wake-time metadata for P07 (07:30 vs 08:30) yielded unchanged time at or above 250 lx. The reported primary window uses the participant-specific 07:30 schedule. Table S2 gives the full-completer fifteen-test screen; five metrics were tested across three endpoints. A longer interval from fitted onset to habitual bedtime does not itself establish a phase advance.

Across the laboratory days, the median within-person coefficient of variation was 65.0% for mean melanopic EDI and 48.3% for hours at or above 250 lx (Figure S7). Daytime coverage was adequate on 74 evenings. Across the 90-minute laboratory intervention itself, 74 recordings were complete and 21 had no light readings (Figure S8). The pooled minute-level median was 6.02 lx melanopic EDI on dim evenings and 682.8 lx on bright evenings. One bright evening contained a 33-minute run below 100 lx. Low recorded light could reflect orientation, occlusion or device removal; it cannot tell us which occurred.

The peak neck-logger reading for P03 recurred on four baseline dates; all eight spectral channels were constant for ten consecutive minutes in the longest run. This pattern is consistent with sensor saturation, but neither a device fault nor the wearer’s exposure can be established. We retained the readings in the P03 calendar plot (Figure S12) and in descriptive baseline and pooled light summaries when the day met the coverage rule (Figure S7). P03 had no qualifying laboratory day, so the flagged values enter none of the laboratory-phase light summaries or light–melatonin regressions.

Wrist activity was recorded in 60-second epochs at the nondominant wrist (eight left, one right). We applied the device-scaled Cole–Kripke sleep–wake scoring rule without Webster rescoring[12,13]. A main-night candidate required five consecutive sleep-scored minutes to start and ten wake-scored minutes to end, with a 160–840-minute duration limit. We required at least 90% recording coverage, no gap longer than five minutes and no discordant device overlap in the search window. These criteria identify periods of relative immobility, not sleep by polysomnography. In 211 qualified nights, the median within-person SD was 72 min for estimated sleep onset, 64 min for final wake and 49 min for midpoint (Figure S9). Figures S10–S18 show the underlying activity and light across calendar days, including missing intervals.

### Activity, light and subsequent glucose

The exploratory cross-domain analysis used each person’s day-to-day deviation in activity or light relative to their own mean. None of nine wrist–melatonin comparisons met the within-family multiplicity criterion (smallest adjusted $p = 0.226$). Measured activity volume was not clearly related to calculated bright-evening suppression (−2.47 percentage points per within-person SD, 95% CI −11.63 to 6.69). We also tested overnight mean, variability, nadir and morning rise from the 24-hour glucose records. Per within-person SD of daytime activity volume, overnight mean glucose differed by +0.79 mg/dL (95% CI −1.13 to 2.70; 94 nights). For hours at or above 250 lx melanopic EDI, the estimate was −0.53 mg/dL (−2.45 to 1.39; 73 nights). None of the twelve activity–glucose or twelve light–glucose contrasts met its family’s multiplicity criterion. These are associations with subsequent night/morning outcomes, not with a full-day glucose mean.

### Timing and secondary measurements

**Questionnaire source checks.** We checked the laboratory ratings against the original survey exports using the participant, submission time and recorded item responses. Eight populated rows in the manually prepared worksheet could not be attributed to an original submission by that participant. We omitted those ratings: seven preceded the pre-exposure reference window and one was in that window. We did not replace missing responses. The next-morning diary records used in Table S1 were matched to their original submissions.

**Bedtime and the laboratory clock.** Participants reported their usual bedtime at online screening and confirmed it by email for group assignment. Each group shared a schedule: the bedtime anchors were 00:00, 22:00, 23:30 and 23:00 for groups 1 through 4, respectively. These are the bedtimes recorded in the session metadata, not nightly sleep-onset estimates. Nominal chamber entry was 5.5 hours before bedtime and departure was 30 minutes before bedtime. The exposure ran from −2.5 to −1 hour on the bright evenings. Profiles use nominal saliva sample numbers; AUC and fitted melatonin onset use recorded collection times. The daytime-light window began at scheduled waking and ended at usual laboratory arrival (6.5 hours before bedtime), not chamber entry.

**Psychomotor vigilance.** Participants pressed a button in response to tones delivered through headphones (PVT-192, Ambulatory Monitoring). Each test lasted 10 minutes, with interstimulus intervals of 1.5–6 seconds and no performance feedback. Participants took turns on a single device. Figure S19F therefore shows scheduled test starts (−5.5, −4.5, −3.5, −2.5, −1.5 and −1 hour), not six simultaneous measurements in each group. For each participant and test we retained numeric reaction times of 100–30,000 ms inclusive and averaged their reciprocals (1,000 divided by reaction time in ms; responses/s). Trials without a reaction time made no contribution. The protocol proposed reaction times and lapse counts; this figure shows mean response speed.

**Skin and core temperature.** Two taped Thermochron iButtons (DS1922L) recorded temperature at the right side of the neck and at the ankle, normally at 60-second intervals. We matched readings to the nearest minute and calculated ankle minus neck temperature only when both sites were available. One neck logger was set to hourly sampling and one final visit lacked usable paired records. For core temperature, participants swallowed an eCelsius Performance capsule (BodyCAP) in the pre-session preparation period; a portable receiver recorded at one-minute intervals. We matched receiver channels to the capsule assigned at each visit. For one evening the stored series came from a different channel than the capsule in the assignment record. We omitted core temperature for that evening only; all nine participants still contributed. For six other visits with invalid receiver clocks, we reconstructed time from the recorded ingestion time and the rise in capsule temperature, assuming one minute per record.

Figures 5, S4, S5 and S19 use temperature records averaged within half-hour bins centered on the plotted times. We checked the intervention contrasts with the artifact rules in the original processing notebooks. For core temperature we kept one record per minute, excluded values outside 36–38°C and removed readings that differed by at least 0.5°C from the preceding in-range reading within a visit. For skin temperature we screened each site within each visit, excluding values or successive differences outside the first or third quartile by more than 1.5 interquartile ranges. With these rules the bright-minus-dim contrast was 0.070°C [−0.002, 0.142] (93 evenings) for core temperature and 0.203°C [−0.186, 0.591] (92 evenings) for the gradient. Before artifact filtering the contrasts were 0.070°C [−0.002, 0.141] (93 evenings) and 0.221°C [−0.175, 0.616] (93 evenings), respectively; brackets give nominal 95% CIs.

**Interstitial glucose.** Participants wore an Abbott FreeStyle Libre 3 or 3 Plus sensor on the back of the nondominant upper arm. We used historic sensor readings (LibreView record type 0; mg/dL; approximately every five minutes), not manual scans. We kept the recorded local clock time, collapsed identical readings at duplicate timestamps and did not fill gaps or discard numeric readings solely because they were low. The evening profiles average readings within the same half-hour bins as temperature. For subsequent-night analyses, the overnight mean and coefficient of variation (100 × SD/mean) use the first eight hours after scheduled bedtime. The nadir is the lowest available half-hour mean in those eight hours, not the lowest individual reading. Morning rise is the mean from hours 8–12 minus the mean from hours 4–8. The mean and SD required at least 80% of expected five-minute readings in the relevant window; the nadir did not have that coverage rule.

**Affect, symptoms and discomfort.** Participants rated their current affect every half hour. Positive affect was the mean of alert, inspired, determined, attentive and active; negative affect was the mean of upset, hostile, ashamed, nervous and afraid (1, not at all; 5, extremely). Symptom burden was the mean of general discomfort, headache, blurred vision, double vision, eye strain, burning eyes, watery eyes, light sensitivity and nausea (1, none; 4, moderate; 7, severe). We averaged available items; a scale with no responses was missing. Light discomfort was a single rating over the preceding five minutes (1, very comfortable; 7, very uncomfortable). Thermal discomfort was the current comfort rating (1, comfortable; 5, extremely uncomfortable), not thermal sensation or temperature preference. For Table S1 we subtracted the mean of the three pre-exposure ratings (−4 to −3 hours) from the mean of the three intervention ratings (−2.5 to −1.5 hours), then compared these changes between conditions.

### ***Figure S1***

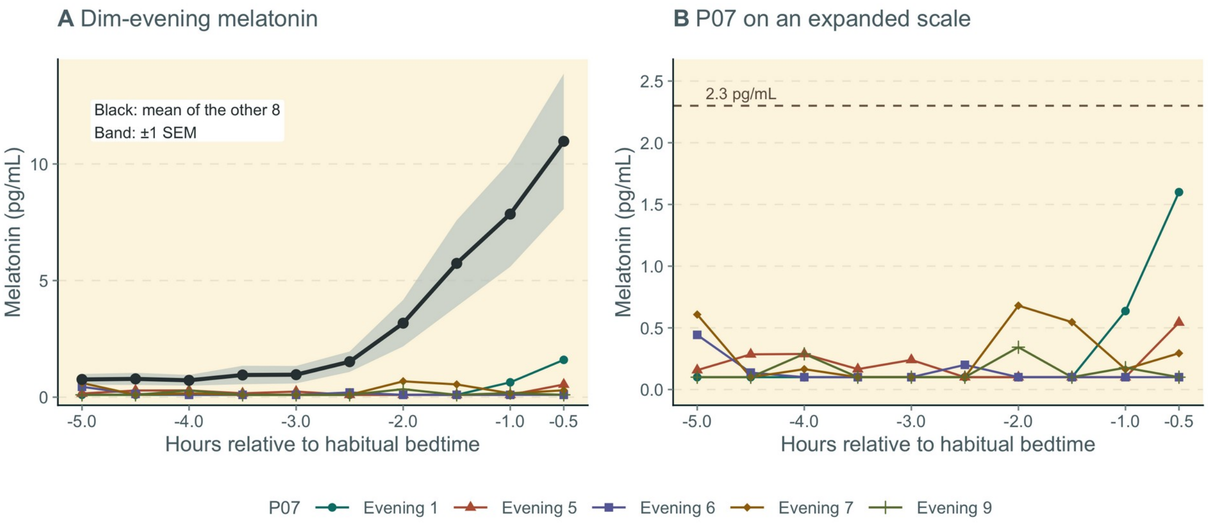


Dim-evening salivary melatonin. A, All five complete profiles from P07 are plotted against the mean for the remaining eight participants. Each comparison participant’s evenings were averaged first, then the eight means were averaged at each sampling time (shading, ±1 SEM). B, The same five P07 evenings on an expanded concentration scale. The horizontal line marks 2.3 pg/mL, the onset-search setting, not an assay limit.

### ***Figure S2***

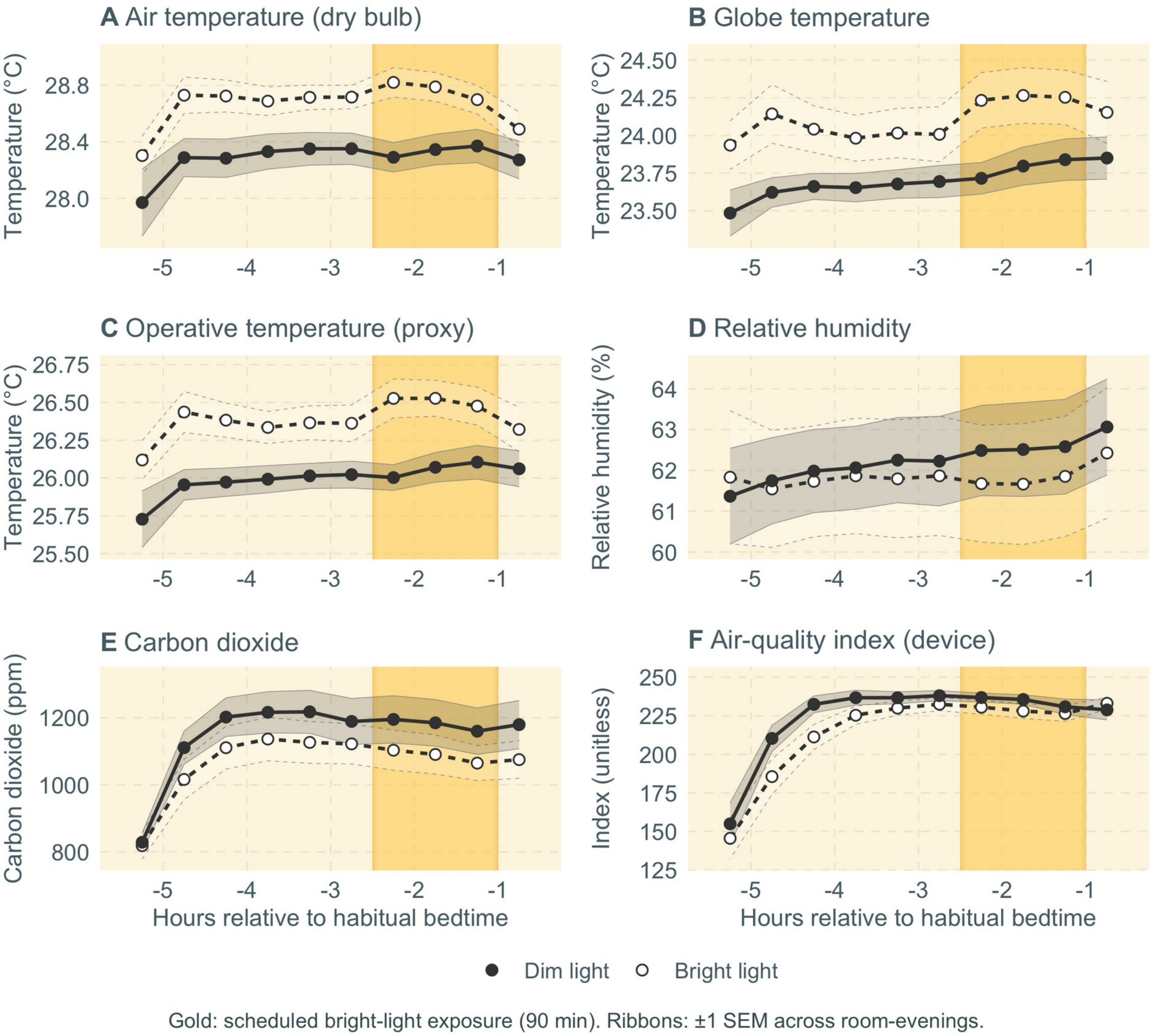


Chamber conditions on 23 dim and 20 bright room-evenings. A, Dry-bulb air temperature; B, globe temperature; C, their average (operative-temperature proxy); D, relative humidity; E, carbon dioxide concentration; F, device-reported air-quality index (accuracy flag ≥2). Points and ribbons show the mean and ±1 SEM across room-evenings with readings in each half-hour bin. Gold marks the scheduled 90-minute bright interval.

#### ***Figure S3***

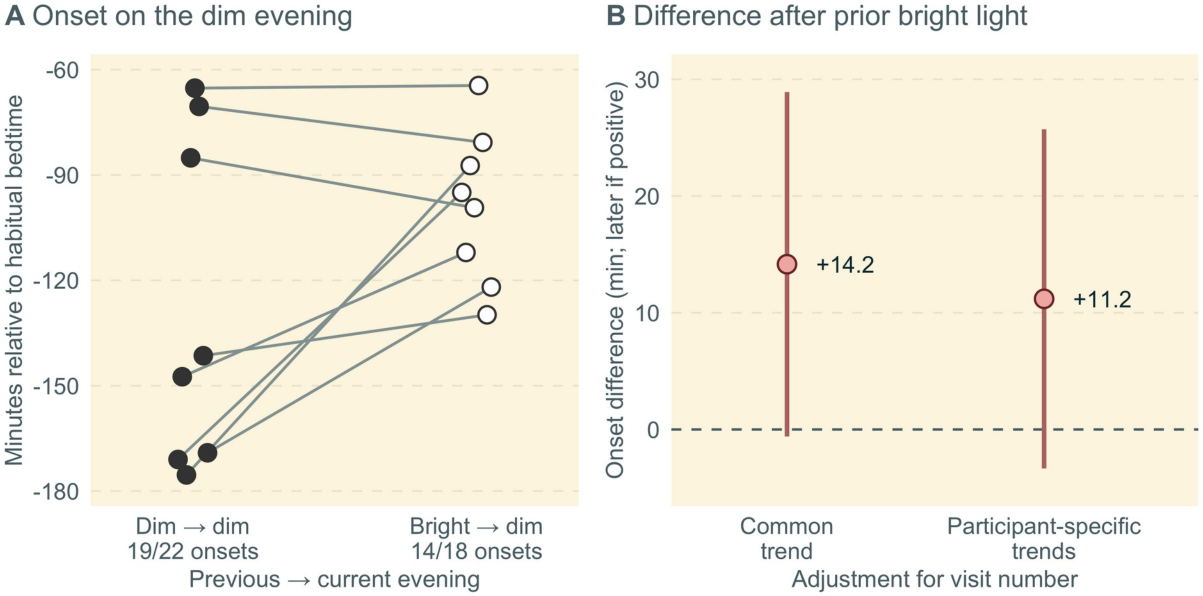


Melatonin onset on a dim evening after bright or dim light the evening before. A, Paired participant means relative to habitual bedtime; negative values are before bedtime. Fill indicates the previous evening’s light, not the current light. Denominators include all nine completers. Relative to Figure 1C (eight people, 36 current-dim transitions), P07 added two bright→dim and two dim→dim transitions, none with an estimable onset. B, Adjusted within-person differences (bright→dim minus dim→dim) with nominal CR2 95% CIs. Both models account for visit number; the second allows the trend to differ by participant. Positive values indicate a later onset after bright light.

### ***Figure S4***

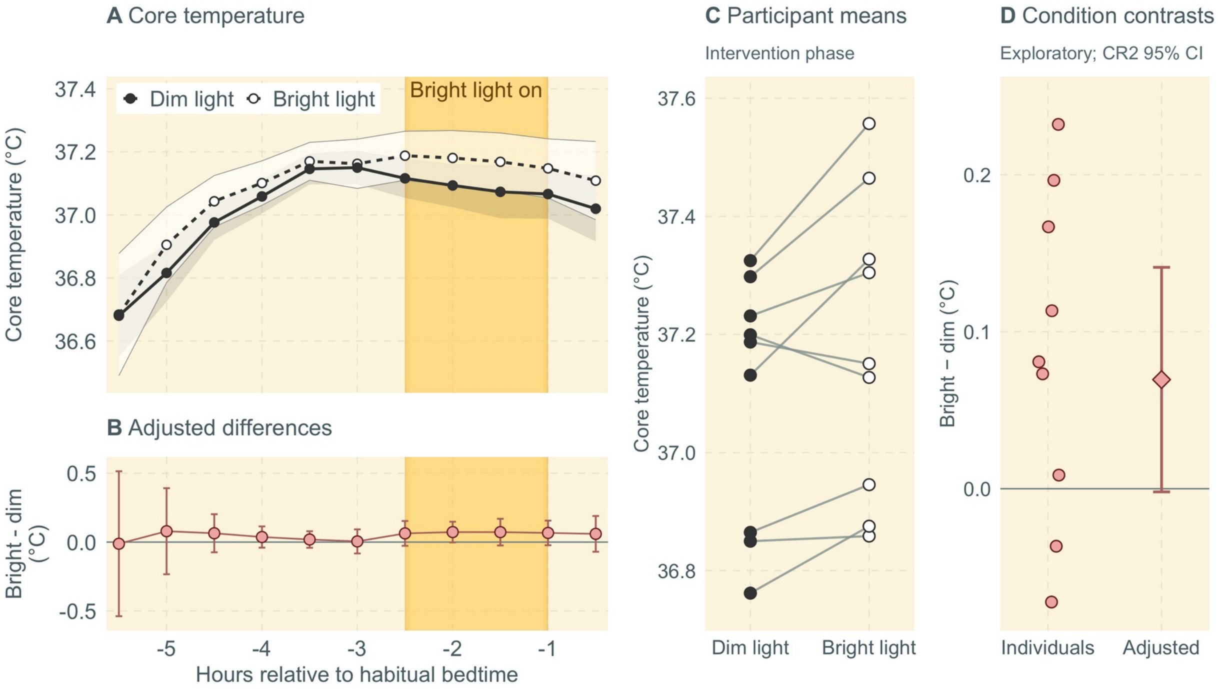


Core temperature under dim and bright light. A, Participant-weighted means ± SEM. B, Adjusted timepoint differences with CR2 95% CIs. C, Paired participant intervention means. D, Individual and adjusted bright-minus-dim contrasts. Gold marks scheduled bright exposure; saturated red marks BH-adjusted $p < 0.05$ in the relevant family.

***Figure S5***

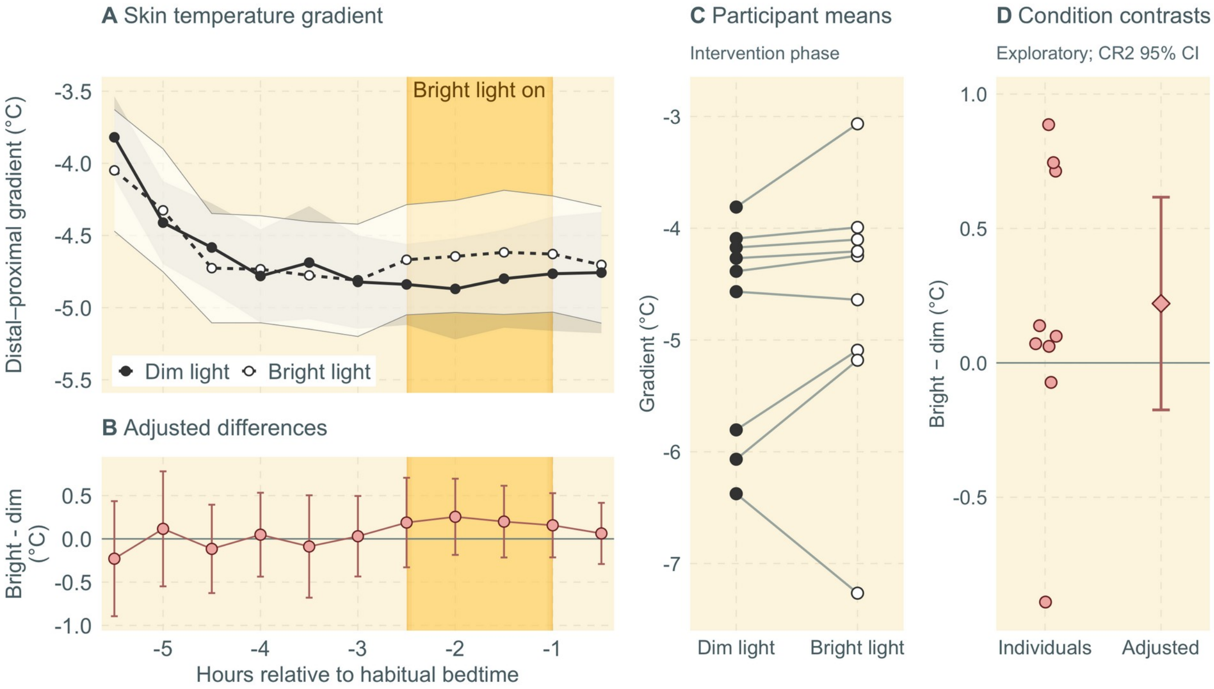


Distal–proximal skin-temperature gradient. Format, intervals, shading and correction families as in Figure S4. Individual differences are shown without significance tests.

#### ***Figure S6***

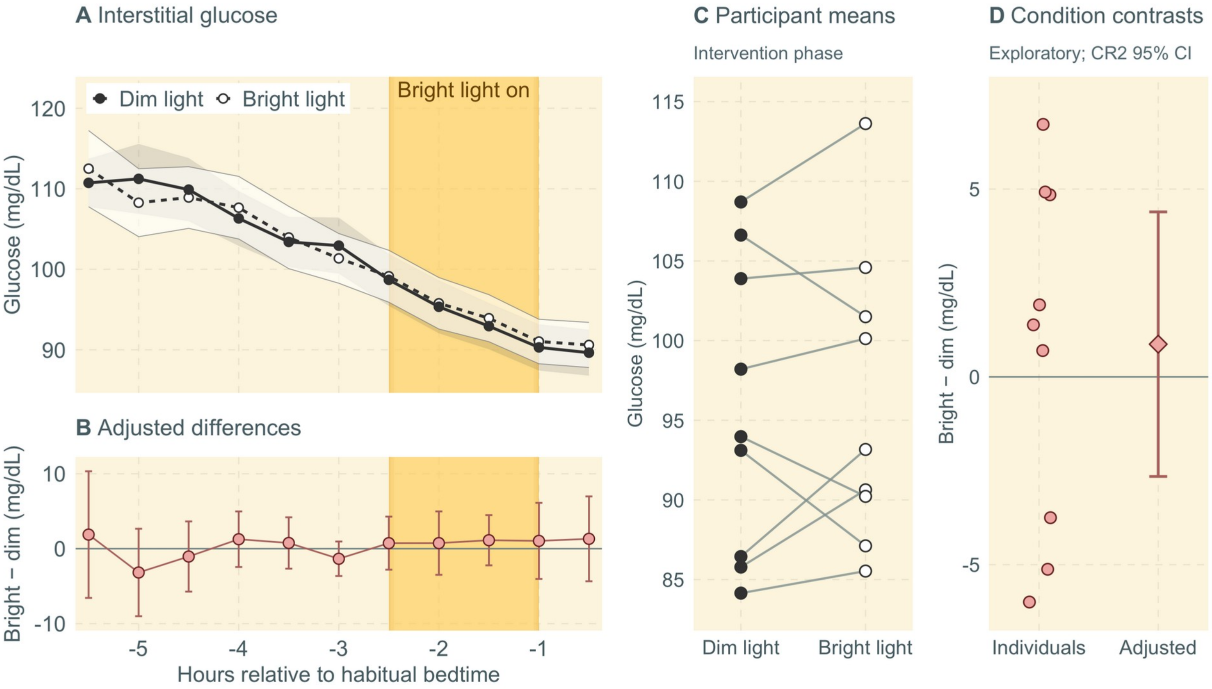


Interstitial glucose under dim and bright light. Format, intervals, shading and correction families as in Figure S4.

#### ***Figure S7***

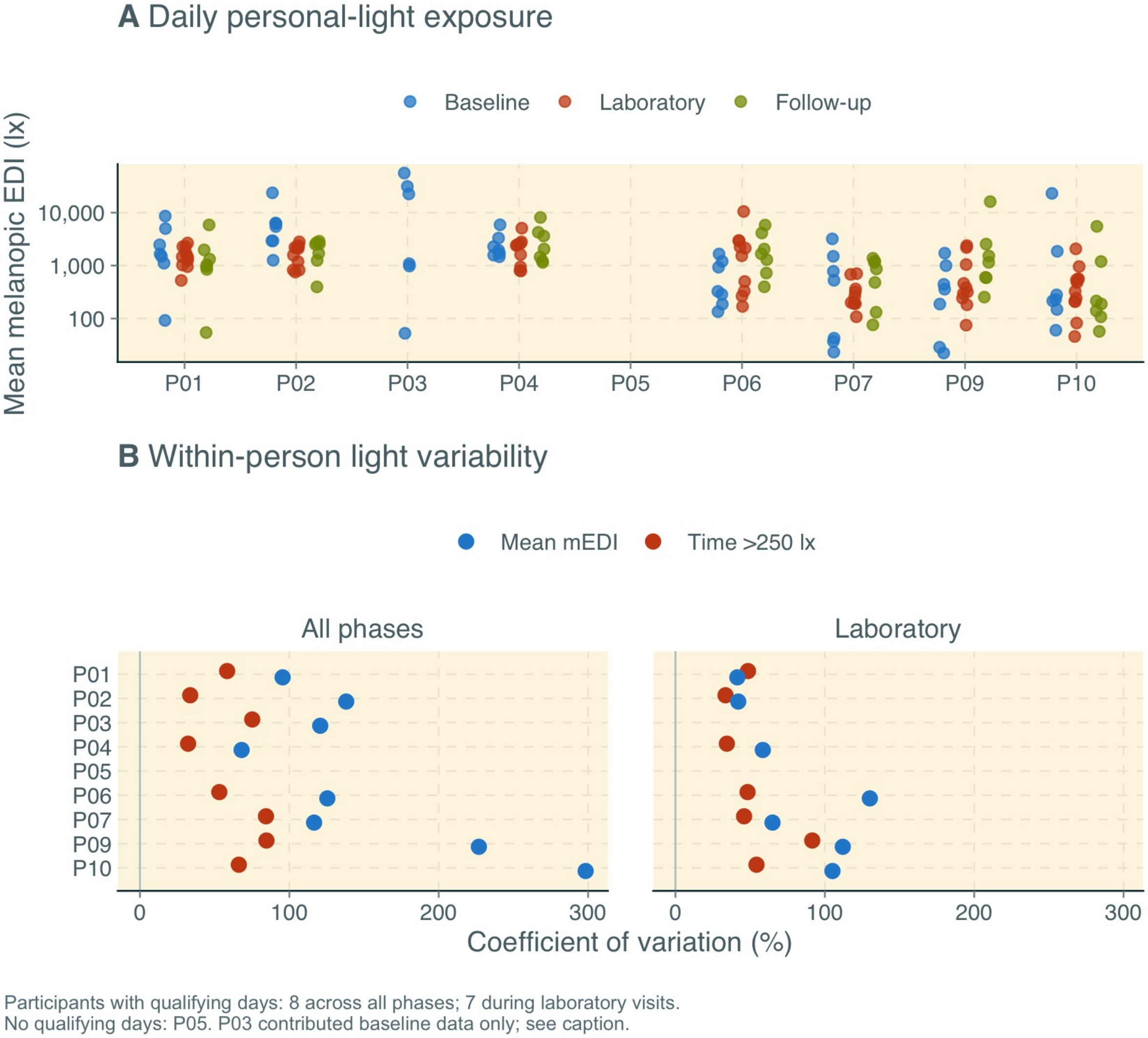


Daytime personal-light variability. A, Each point represents a coverage-qualified day. B, Within-person coefficients of variation. Eight participants contributed 178 days across phases; seven contributed 74 laboratory-phase days. P07 is included; P03 contributed baseline data only. Repeated upper-limit readings for P03 were retained as recorded, not interpreted as verified exposure; see supplementary light methods. Coverage does not establish wear.

### ***Figure S8***

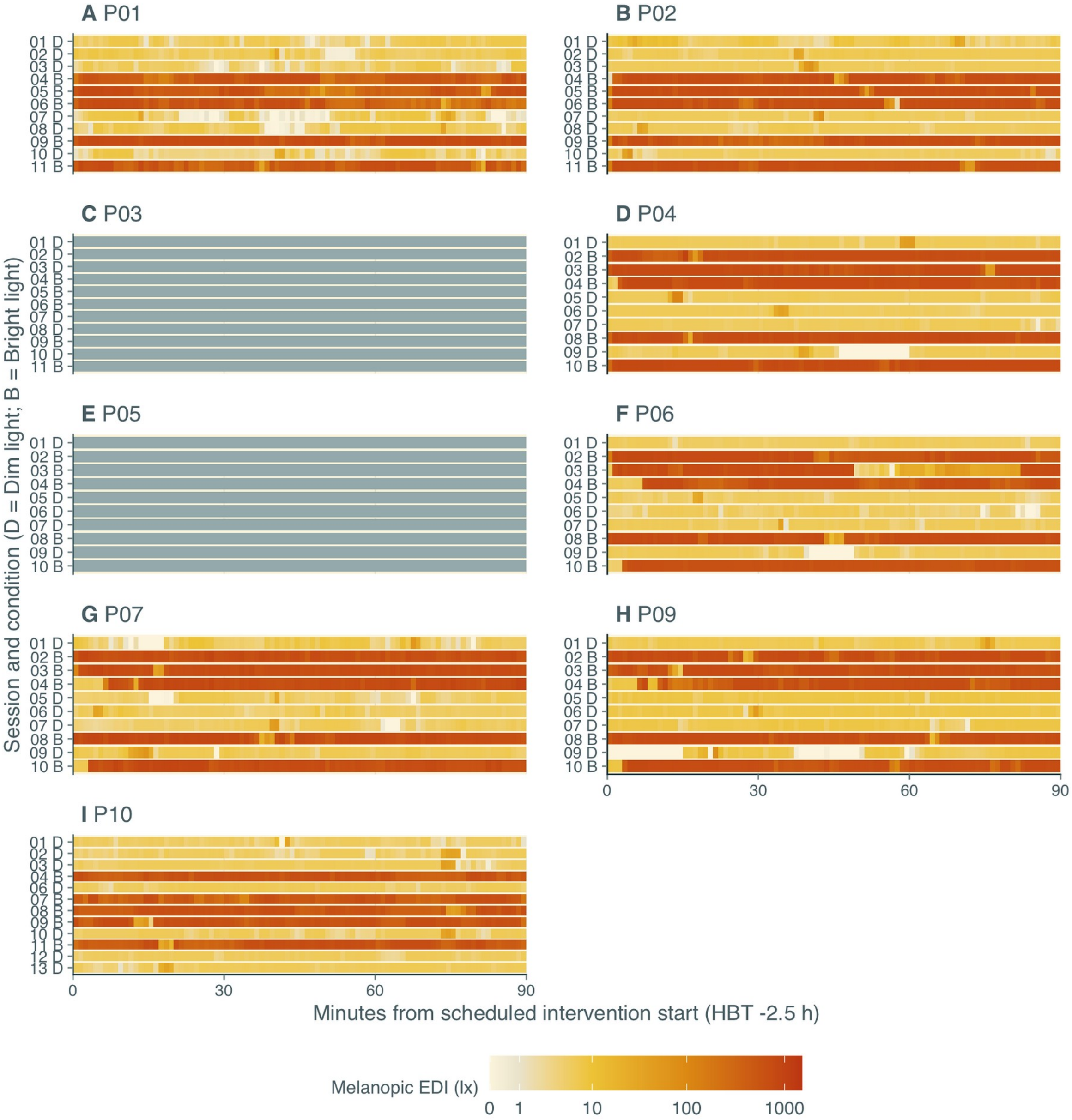


Personal melanopic EDI during each scheduled 90-minute exposure. Rows identify valid laboratory evenings and assigned condition in each participant; gray is missing, not darkness. The sensor measures at the neck, not at the eye.

### ***Figure S9***

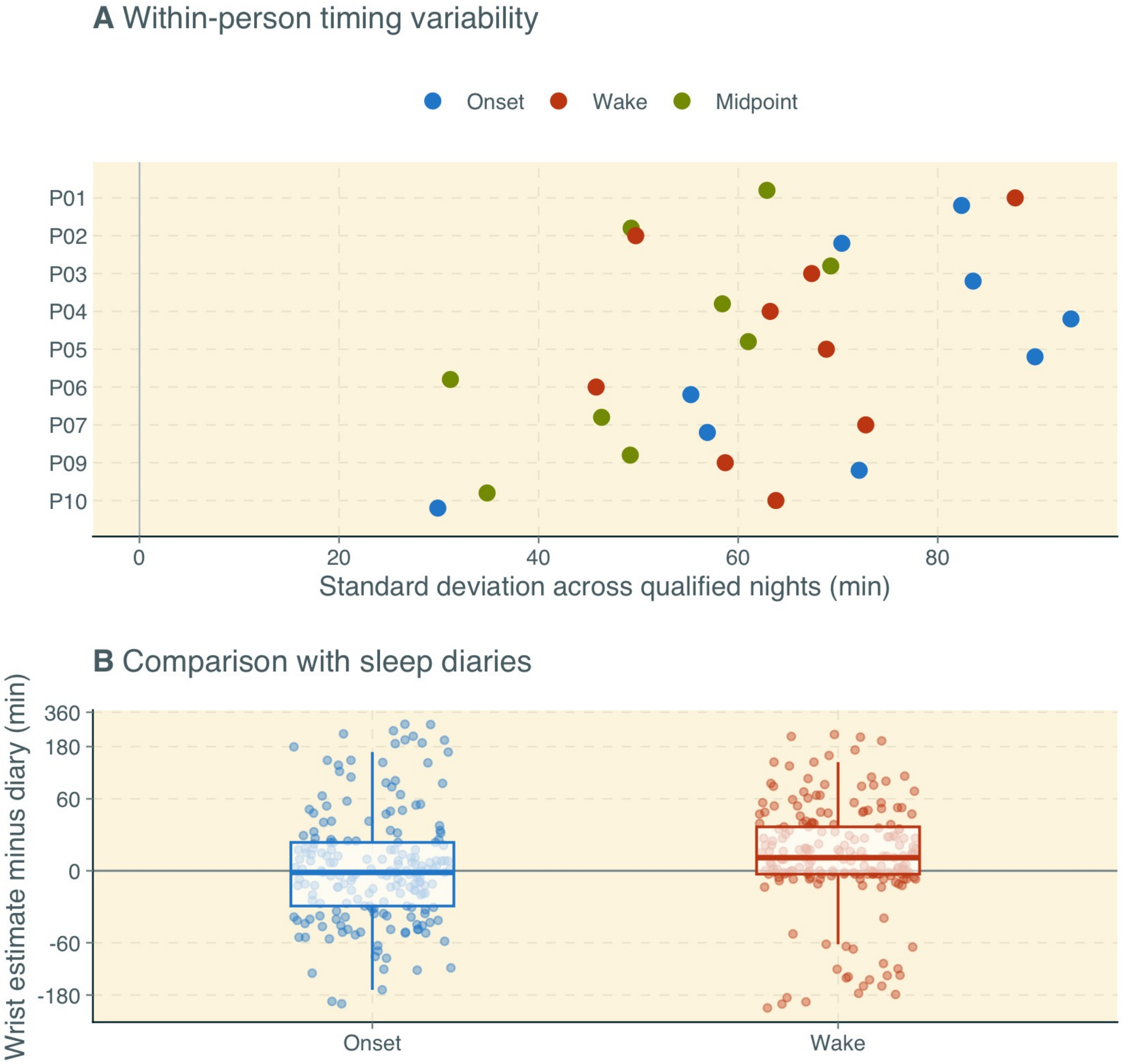


Wrist-derived variability in sleep timing and agreement with morning diaries. A, Within-person SDs; B, algorithm minus diary timing on paired nights. Positive values are later estimates from the wrist. Quiet wake cannot reliably be distinguished from sleep.

#### ***Figure S10***

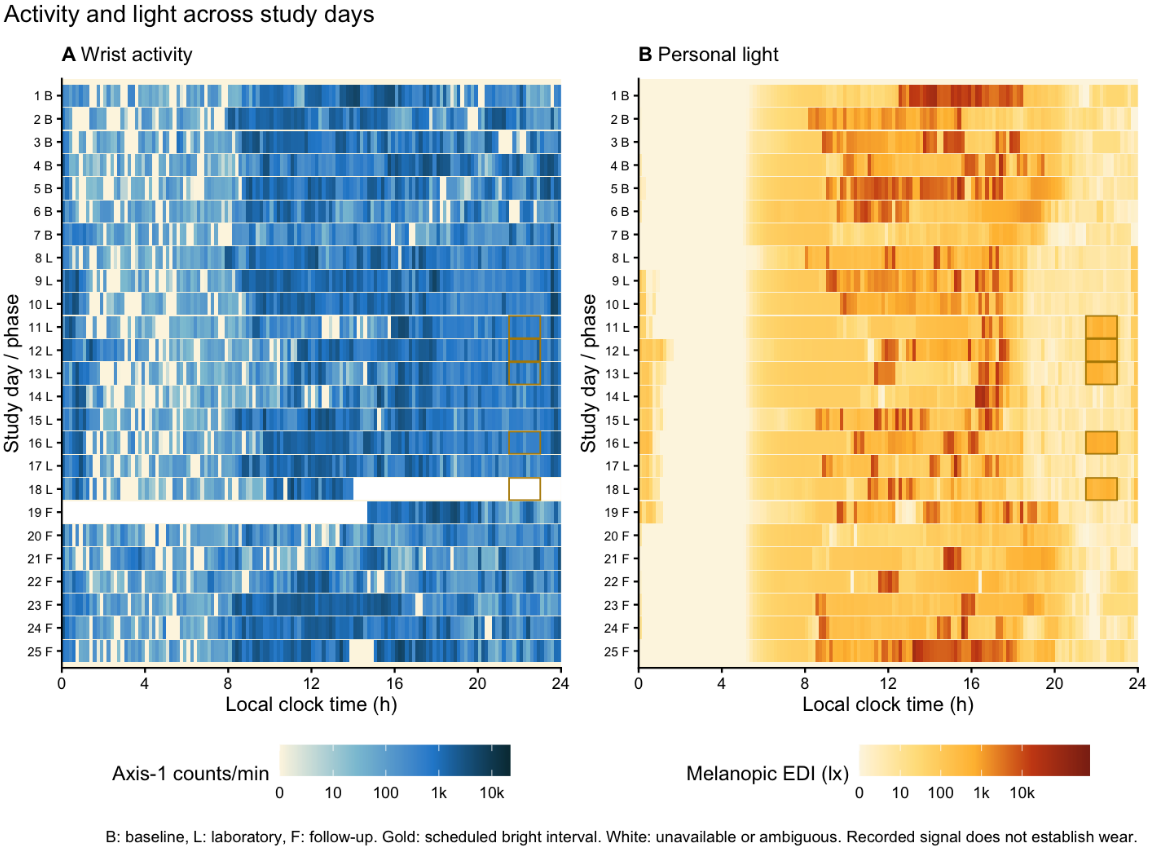


Activity and personal light across days for P01. Rows are local calendar days. Each ten-minute tile requires at least eight observed minutes. Wrist readings are omitted throughout handovers when the wearer cannot be identified. Missing tiles are not zeros; recorded inactivity is not proof of sleep or nonwear.

#### ***Figure S11***

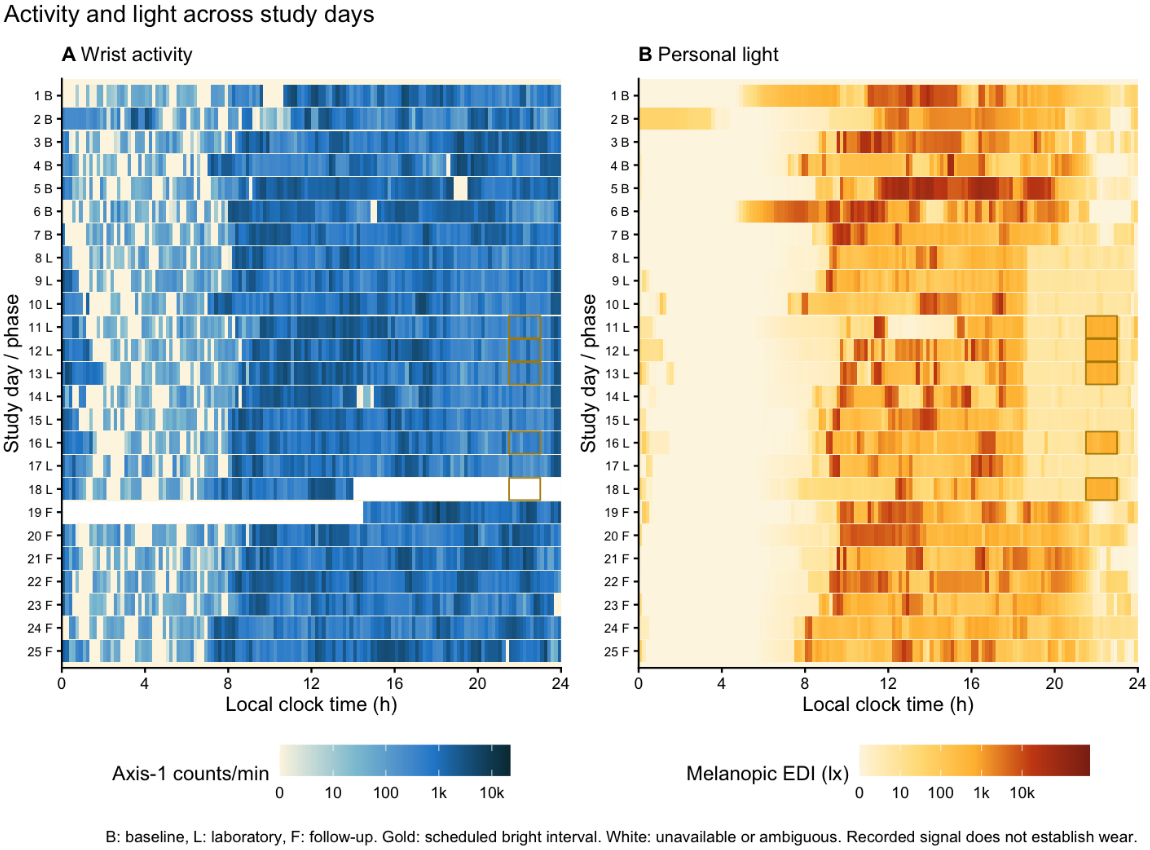


Activity and personal light across days for P02. Rows are local calendar days. Each ten-minute tile requires at least eight observed minutes. Wrist readings are omitted throughout handovers when the wearer cannot be identified. Missing tiles are not zeros; recorded inactivity is not proof of sleep or nonwear.

#### ***Figure S12***

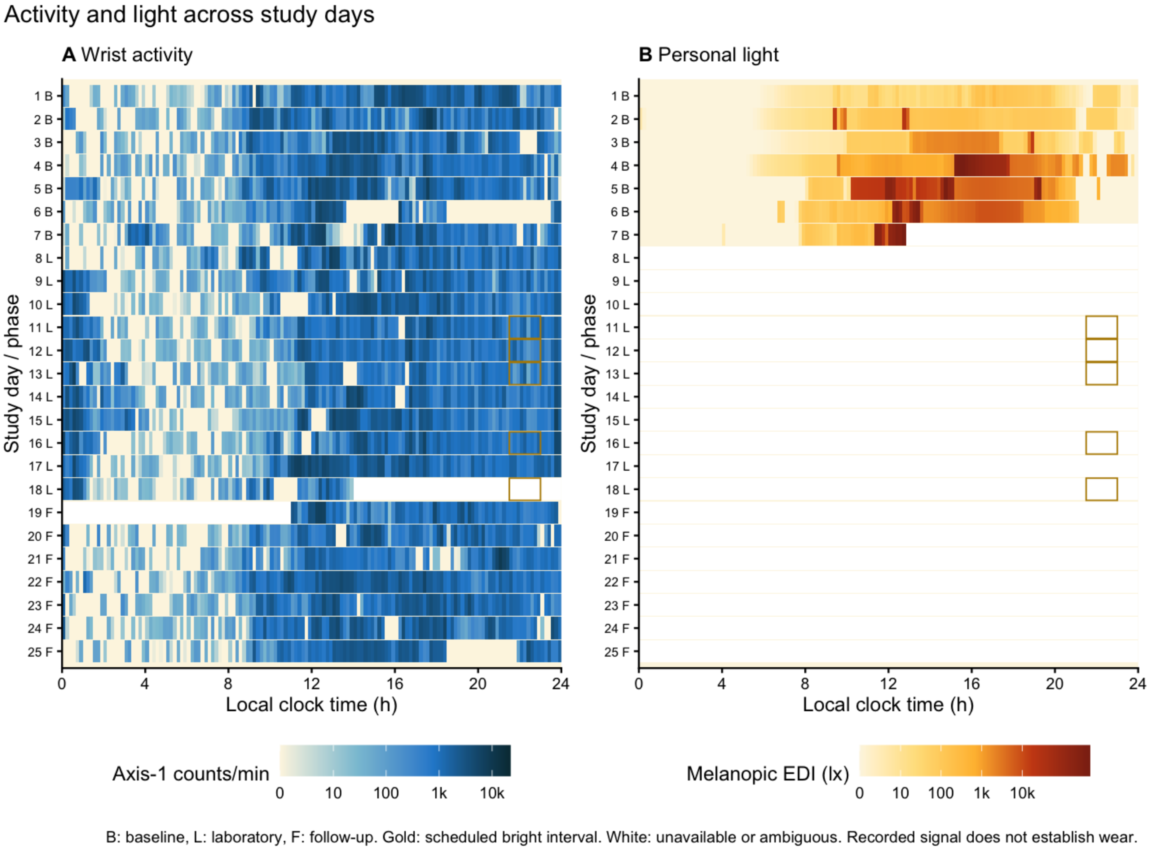


Activity and personal light across days for P03. Rows are local calendar days. Each ten-minute tile requires at least eight observed minutes. Wrist readings are omitted throughout handovers when the wearer cannot be identified. Missing tiles are not zeros; recorded inactivity is not proof of sleep or nonwear.

#### ***Figure S13***

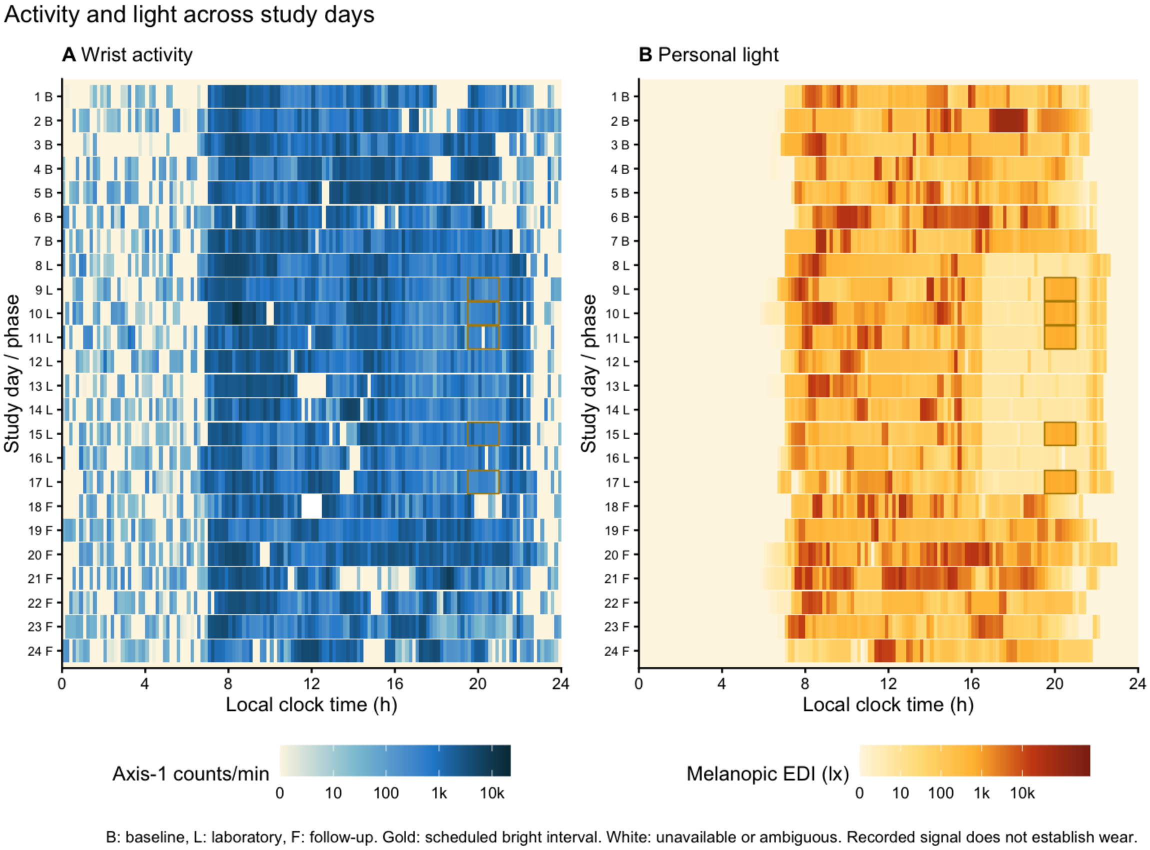


Activity and personal light across days for P04. Rows are local calendar days. Each ten-minute tile requires at least eight observed minutes. Wrist readings are omitted throughout handovers when the wearer cannot be identified. Missing tiles are not zeros; recorded inactivity is not proof of sleep or nonwear.

### ***Figure S14***

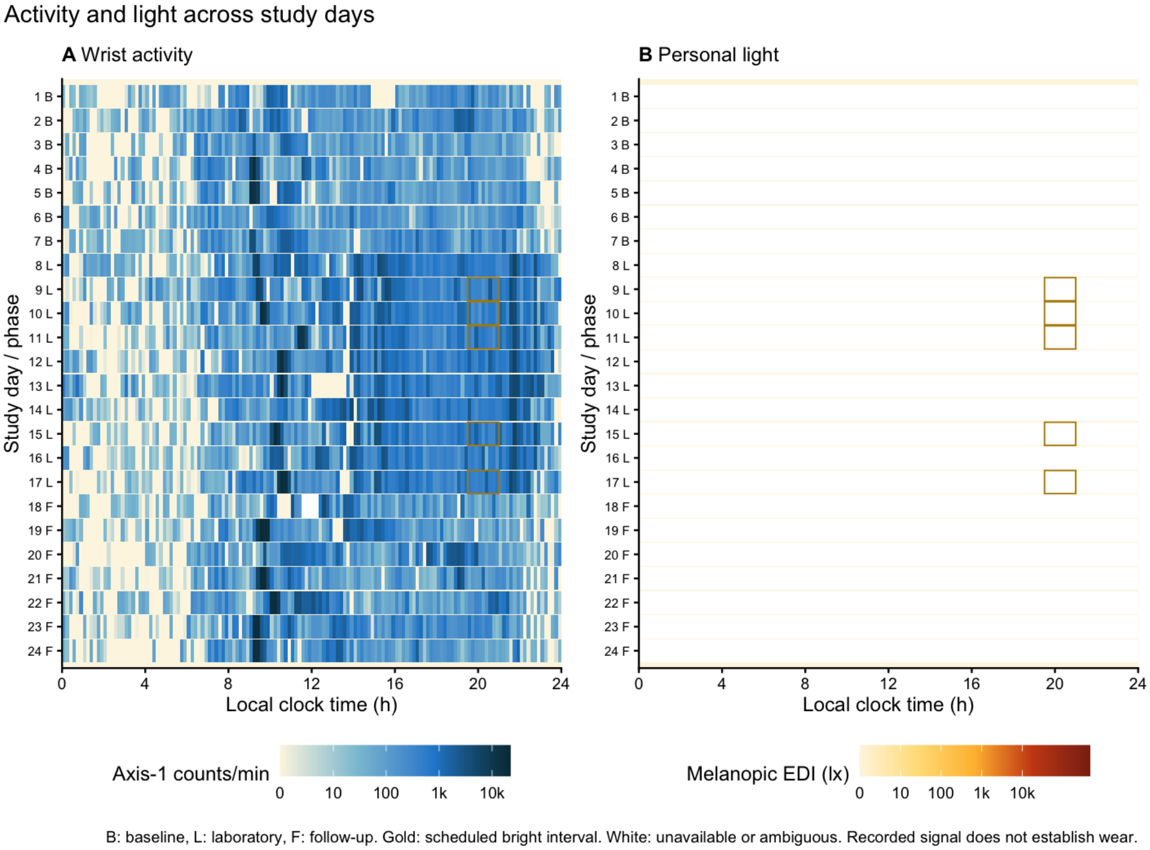


Activity and personal light across days for P05. Rows are local calendar days. Each ten-minute tile requires at least eight observed minutes. Wrist readings are omitted throughout handovers when the wearer cannot be identified. Missing tiles are not zeros; recorded inactivity is not proof of sleep or nonwear.

### ***Figure S15***

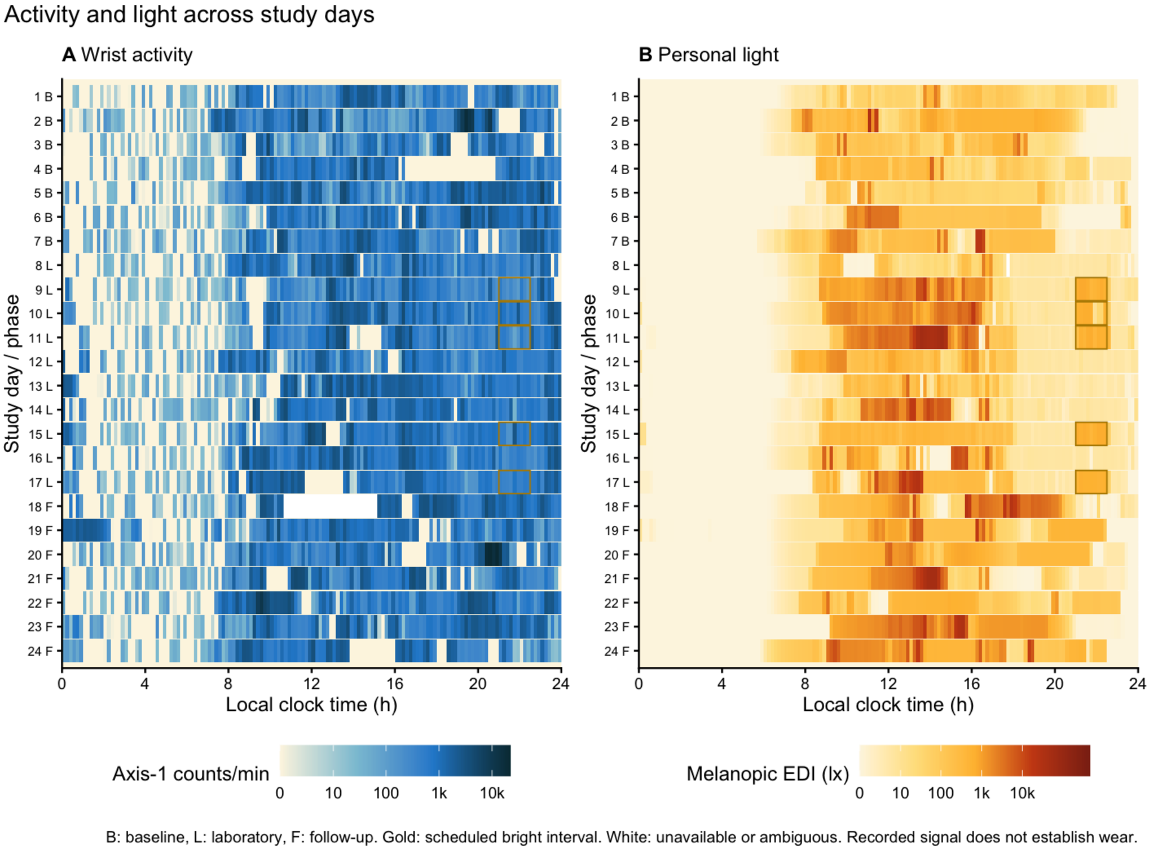


Activity and personal light across days for P06. Rows are local calendar days. Each ten-minute tile requires at least eight observed minutes. Wrist readings are omitted throughout handovers when the wearer cannot be identified. Missing tiles are not zeros; recorded inactivity is not proof of sleep or nonwear.

#### ***Figure S16***

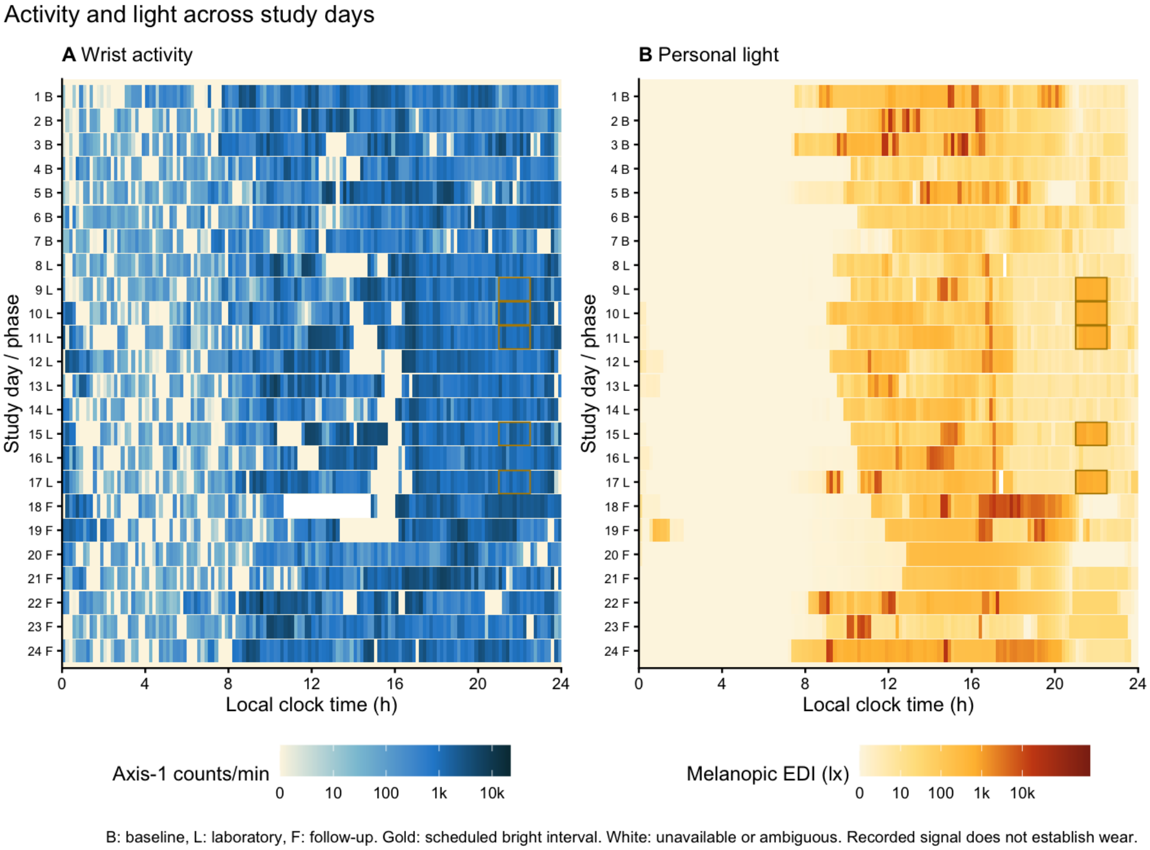


Activity and personal light across days for P07. Rows are local calendar days. Each ten-minute tile requires at least eight observed minutes. Wrist readings are omitted throughout handovers when the wearer cannot be identified. Missing tiles are not zeros; recorded inactivity is not proof of sleep or nonwear.

#### ***Figure S17***

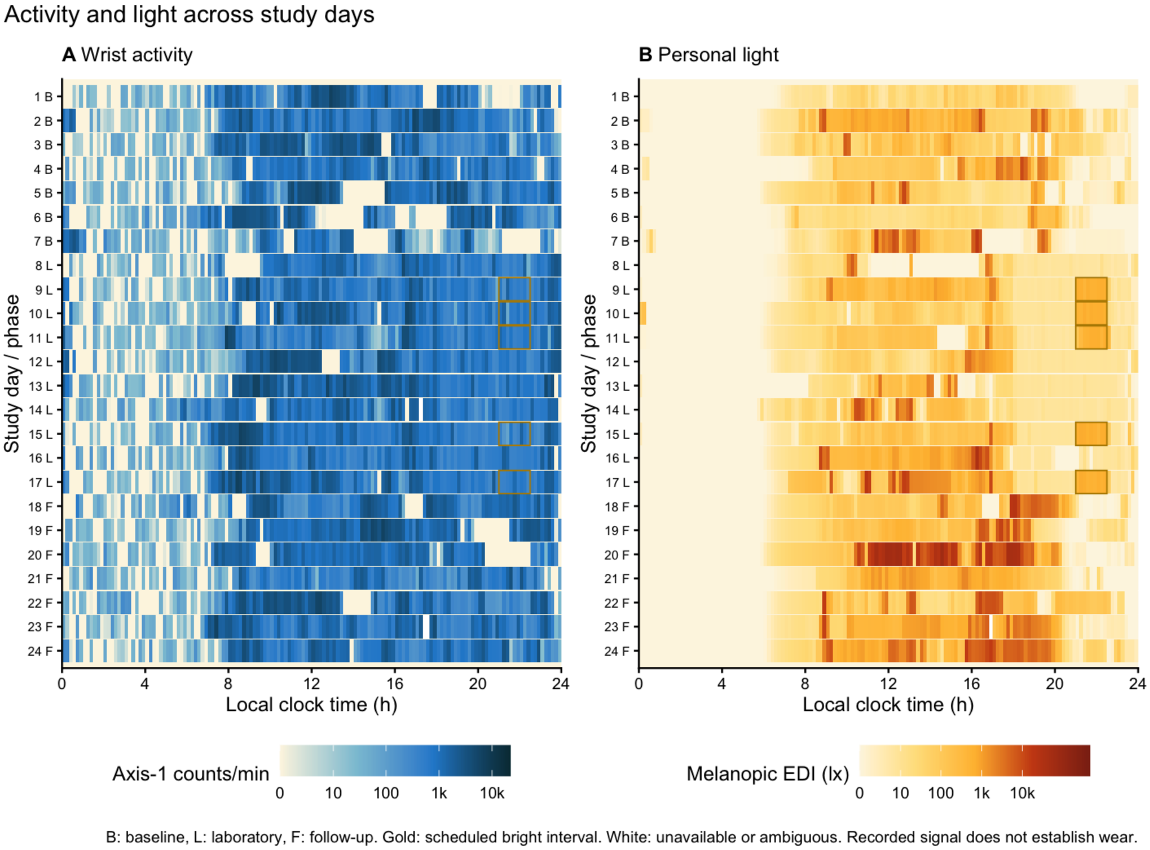


Activity and personal light across days for P09. Rows are local calendar days. Each ten-minute tile requires at least eight observed minutes. Wrist readings are omitted throughout handovers when the wearer cannot be identified. Missing tiles are not zeros; recorded inactivity is not proof of sleep or nonwear.

#### ***Figure S18***

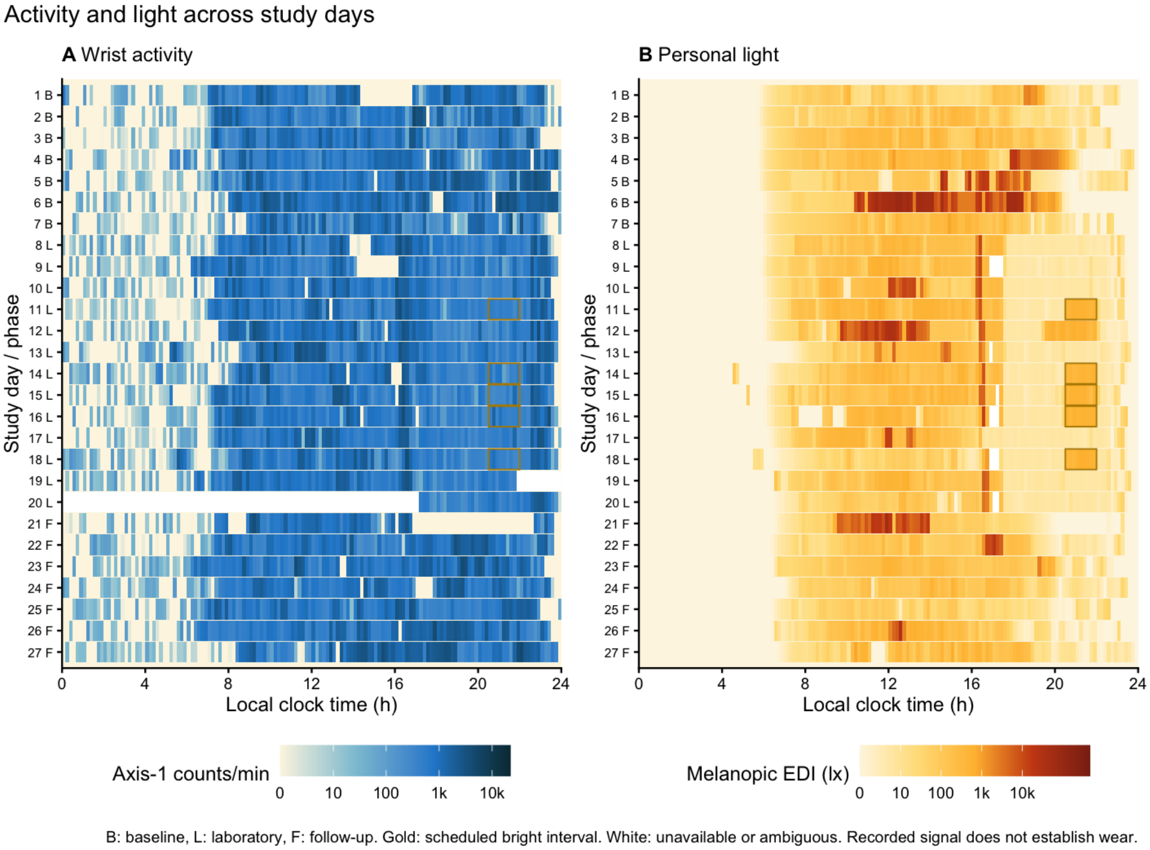


Activity and personal light across days for P10. Rows are local calendar days. Each ten-minute tile requires at least eight observed minutes. Wrist readings are omitted throughout handovers when the wearer cannot be identified. Missing tiles are not zeros; recorded inactivity is not proof of sleep or nonwear.

#### *Figure S19*

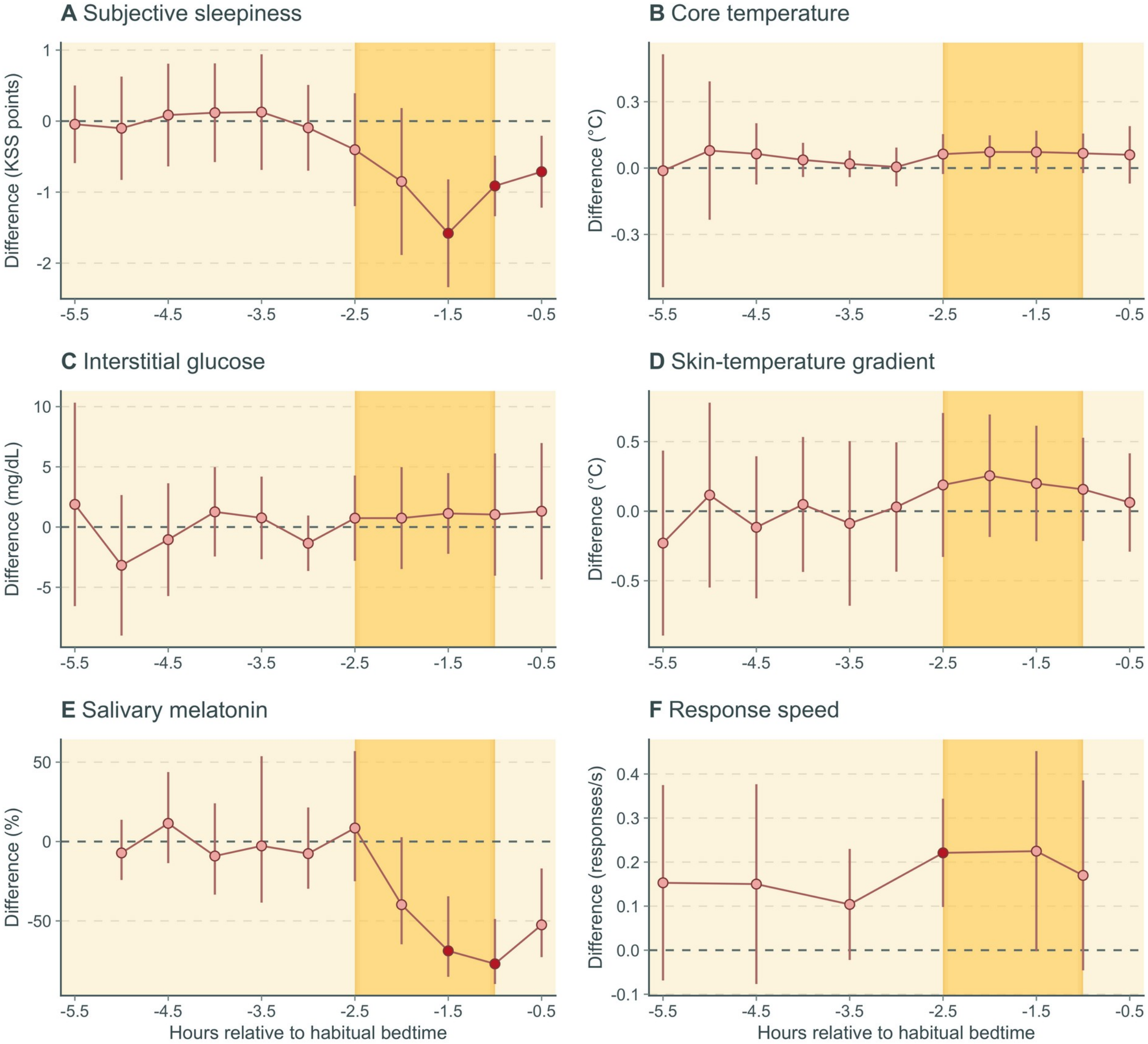


Adjusted timepoint contrasts in all completers. Positive values mean higher under bright light. Participant fixed effects and session number; participant-cluster CR2 intervals. Melatonin is the percentage difference in concentration + 0.1 pg/mL; other outcomes retain their natural units. Saturated red marks BH-adjusted $p < 0.05$ across timepoints within that outcome. Gold marks the scheduled bright interval.

### ***Figure S20***

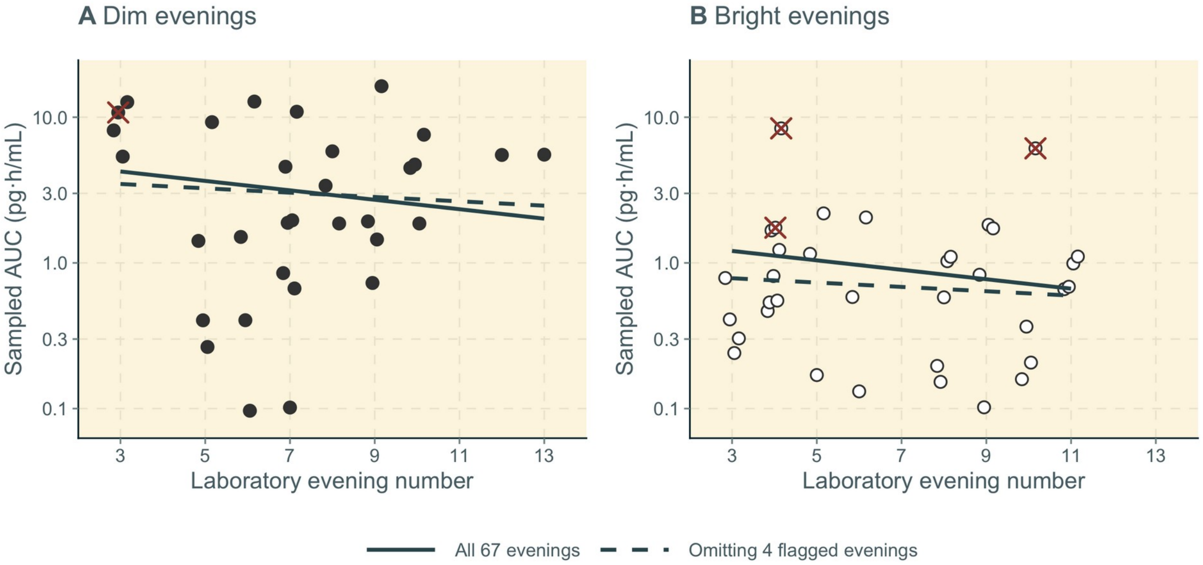


Session trend in the reference-qualified melatonin analysis. A, Dim evenings; B, bright evenings. Each point is one observed intervention-sample AUC (logarithmic axis); small horizontal offsets separate observations at the same session number. Crosses mark the four evenings with Cook’s distance > 4/67. Curves show fitted AUC at a participant random intercept of zero, with all 67 evenings or after omitting those four. Both models adjust for current exposure and assume a common linear session effect on log AUC. The deletion is diagnostic only.

***Figure S21***

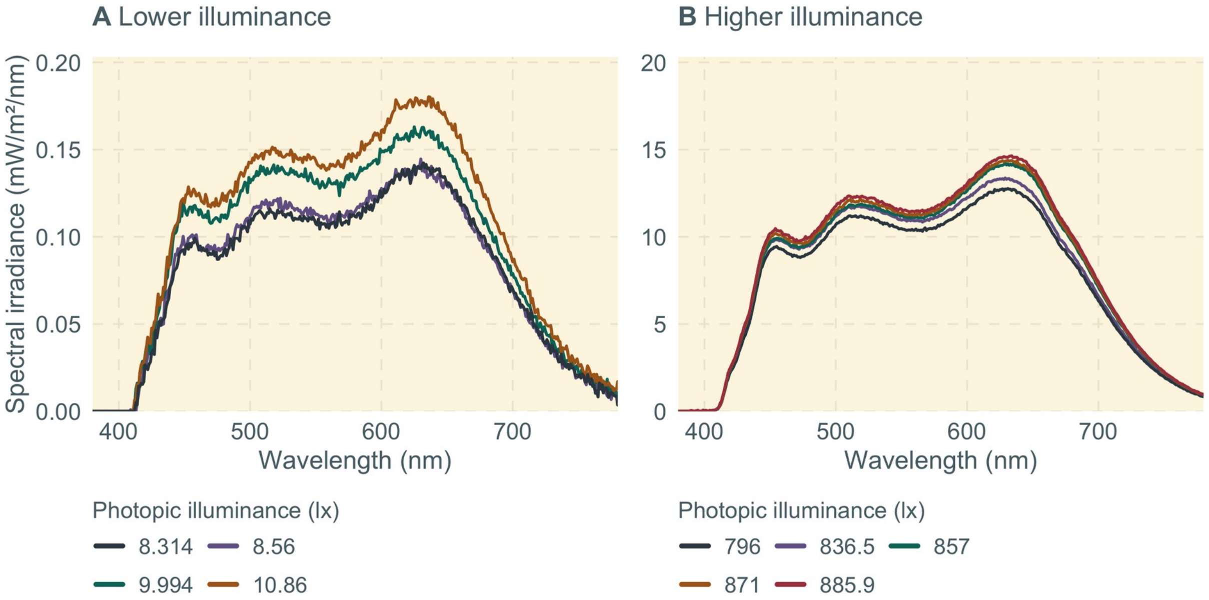


Spectral irradiance of the laboratory lighting. A, Four distinct spectra in the dim illuminance range (8.3–10.9 lx). B, Five in the bright range (796–886 lx). Each line shows one measured spectrum at 1-nm intervals on 24 February 2025. The panels use different vertical scales to show spectral structure at both levels; the spectra are not normalized. Four identical exports at 8.560 lx are shown as one trace. Measurements were made in the plane of the eyes at the seating positions; individual files do not identify the seat.

***Table S1***

**Subjective responses and next-morning sleep.** Adjusted bright-minus-dim differences on the original scales. For subjective domains the outcome is intervention minus pre-exposure; for diaries it is the following morning’s report. Positive values denote higher scores or later reported times, not necessarily improvement. Brackets give nominal 95% CIs. We adjusted $p$ values separately for the five domains and seven diary outcomes. Asterisks mark adjusted $p$ values: * $p < 0.05$, ** $p < 0.01$, *** $p < 0.001$.

| Outcome | Evenings | Difference [95% CI] | Adjusted p |
| --- | ---: | --- | --- |
| Light discomfort (points) | 95 | 1.00 [-0.24, 2.25] | 0.252 |
| Negative affect (points) | 95 | 0.11 [-0.07, 0.30] | 0.264 |
| Positive affect (points) | 95 | 0.27 [0.11, 0.43] | 0.025* |
| Symptoms (points) | 95 | 0.11 [-0.10, 0.32] | 0.264 |
| Thermal discomfort (points) | 95 | 0.15 [-0.13, 0.42] | 0.264 |
| Attempted sleep (min) | 93 | 4.95 [-50.92, 60.83] | 0.843 |
| Final wake (min) | 93 | 7.93 [-11.52, 27.38] | 0.655 |
| Time in bed (h) | 87 | 0.24 [0.04, 0.45] | 0.102 |
| Sleep latency (min) | 93 | 2.82 [-1.05, 6.69] | 0.307 |
| Awakenings (count) | 93 | 0.19 [0.02, 0.35] | 0.102 |
| Sleep quality (points) | 93 | -0.12 [-0.63, 0.38] | 0.687 |
| Restedness (points) | 93 | -0.12 [-0.59, 0.35] | 0.687 |

***Table S2***

**Daytime light and evening melatonin.** Within-person contrasts per pooled within-person SD of exposure; adjusted for participant mean and session, and for current condition where applicable. Log AUC is in natural-log units, the onset interval in hours before habitual bedtime, and suppression in percentage points. We calculated suppression on bright evenings only. Mean and median EDI were transformed as $\ln(\text{value} + 1)$; mean log EDI was the mean of minute-level $\log10(\text{EDI} + 1)$. Asterisks mark adjusted $p$ values: * $p < 0.05$, ** $p < 0.01$, *** $p < 0.001$.

| Metric | Outcome | Evenings | Slope | Adjusted p |
| --- | --- | ---: | --- | --- |
| Mean log EDI | Log AUC | 74 | 0.22 | 0.082 |
| Mean log EDI | Onset interval | 52 | 0.26 | 0.0096** |
| Mean log EDI | Suppression | 35 | -4.44 | 0.493 |
| Mean EDI | Log AUC | 74 | 0.24 | 0.059 |
| Mean EDI | Onset interval | 52 | 0.23 | 0.023* |
| Mean EDI | Suppression | 35 | -8.08 | 0.203 |
| Median EDI | Log AUC | 74 | 0.16 | 0.203 |
| Median EDI | Onset interval | 52 | 0.23 | 0.019* |
| Median EDI | Suppression | 35 | -2.55 | 0.669 |
| Hours ≥10 lx | Log AUC | 74 | 0.06 | 0.669 |
| Hours ≥10 lx | Onset interval | 52 | 0.09 | 0.415 |
| Hours ≥10 lx | Suppression | 35 | -0.38 | 0.941 |
| Hours ≥250 lx | Log AUC | 74 | 0.35 | 0.007** |
| Hours ≥250 lx | Onset interval | 52 | 0.35 | <0.001*** |
| Hours ≥250 lx | Suppression | 35 | -7.84 | 0.203 |

#### ***Table S3***

**Carryover estimates with and without adjustment for visit and shared room-evening.**

Each entry is a ratio [nominal 95% Wald CI]. The eight-person set met the dim-reference criterion; the nine-person set includes all completers. Both sets cover 33 distinct room-evenings. Original: visit-adjusted acute model only. Visit: linear visit term in all models. Room: visit-adjusted models with an additional random intercept for room-evening.

**A. Melatonin levels:** bright versus dim on the indicated evening. N/n = participants/evenings.

| Model | N/n | Current | Prior 1 | Prior 2 |
| --- | --- | --- | --- | --- |
| Original | 8/67 | 0.28 [0.19, 0.42] | 0.95 [0.65, 1.41] | 0.83 [0.56, 1.21] |
| Visit | 8/67 | 0.28 [0.19, 0.42] | 0.95 [0.66, 1.38] | 0.90 [0.62, 1.32] |
| Visit + room | 8/67 | 0.28 [0.18, 0.43] | 0.94 [0.62, 1.44] | 0.90 [0.59, 1.38] |
| Original | 9/75 | 0.31 [0.22, 0.45] | 0.96 [0.67, 1.37] | 0.83 [0.58, 1.19] |
| Visit | 9/75 | 0.31 [0.22, 0.45] | 0.93 [0.66, 1.32] | 0.90 [0.63, 1.28] |
| Visit + room | 9/75 | 0.31 [0.20, 0.47] | 0.94 [0.62, 1.42] | 0.88 [0.58, 1.34] |

**B. Modification of suppression:** change in the current bright:dim AUC ratio after earlier bright versus dim light.

| Model | N/n | Prior 1 | Prior 2 | Joint $\chi^2$; p |
| --- | --- | --- | --- | --- |
| Original | 8/67 | 1.50 [0.71, 3.15] | 1.89 [0.90, 3.98] | 4.23; 0.121 |
| Visit | 8/67 | 0.88 [0.37, 2.08] | 2.33 [1.11, 4.91] | 4.82; 0.090 |
| Visit + room | 8/67 | 0.86 [0.35, 2.12] | 2.31 [1.06, 5.06] | 3.85; 0.146 |
| Original | 9/75 | 1.53 [0.78, 3.01] | 2.12 [1.07, 4.19] | 6.42; 0.040 |
| Visit | 9/75 | 0.93 [0.42, 2.08] | 2.60 [1.30, 5.20] | 7.12; 0.028 |
| Visit + room | 9/75 | 0.92 [0.39, 2.16] | 2.54 [1.20, 5.38] | 4.95; 0.084 |

All models used gamma AUC with a log link and a participant random intercept. Let C denote current light and L1 and L2 the conditions one and two evenings earlier (bright = 1, dim = 0). The fixed predictors in the original acute, one-lag and two-lag models were C + visit, C + L1 and C + L1 + L2, respectively. Modification adds C × L1 and C × L2 to the two-lag model. The joint likelihood-ratio test compares those two fits on the same observations; a multiplier above one indicates weaker suppression after earlier bright light. The intervals for separate coefficients are not simultaneous.

Twenty-five of the 33 complete-history room-evenings had observations from more than one person. All crossed-intercept fits converged without singularity. For the interaction models the estimated room-evening standard deviation was 0.20 (eight participants) and 0.24 (nine) on the log scale. Only four cohorts supplied the 33 occasions, so these variance estimates and the joint tests warrant caution.

**Exploratory comparison by sample delivery.** The first laboratory export covered five participants (20 dim and 23 bright evenings); the second covered three (12 dim and 12 bright). In the eight-person primary set, the within-person geometric bright:dim AUC ratios were 0.27 and 0.28, respectively. The ratio of these ratios was 1.04 (nominal 95% CI 0.11–9.87; $p = 0.969$). This post hoc model of log AUC included participant fixed effects, linear visit and a condition-by-delivery interaction, with participant-clustered CR2 uncertainty. Neither participants nor cohorts crossed deliveries, and assay plates were unidentified. The wide interval does not establish agreement between deliveries or isolate a laboratory batch effect.

#### ***Table S4***

**Low melatonin concentrations and sensitivity to their quantitative use.** Panel A counts samples 7–9 below the assay detection limit (0.5 pg/mL) out of all samples contributing to the primary models. The same eight participants contributed 67 evenings. The workbooks report numeric results, not censoring flags; 35 of these 201 samples were reported as exactly 0.1 pg/mL.

| A. Participant | Dim, below/total | Bright, below/total |
| --- | --- | --- |
| P01 | 1/12 | 3/15 |
| P02 | 0/12 | 10/15 |
| P03 | 0/12 | 0/15 |
| P04 | 5/12 | 6/12 |
| P05 | 6/12 | 7/12 |
| P06 | 8/12 | 8/12 |
| P09 | 0/12 | 3/12 |
| P10 | 0/12 | 1/12 |
| All | 20/96 | 38/105 |

For panel B, we treated each reported concentration below 0.5 pg/mL as an interval from zero to 0.5. We integrated these bounds at the recorded sample times to bound the evening AUC. The gamma model used the density for exact AUCs and the probability within bounds for uncertain AUCs, including evenings with three low readings. This assumes the bounds, not the pattern of low samples, carry the relevant information. Both fits used the same participant intercept, linear visit term and numerical integration. Brackets give nominal 95% Wald intervals. The joint test compares the interaction and two-lag additive models (2 df).

| B. Contrast | Reported [95% CI] | Interval [95% CI] |
| --- | --- | --- |
| Acute suppression (%) | 71.6 [57.7, 80.9] | 70.6 [57.7, 79.6] |
| One evening earlier: AUC ratio | 0.94 [0.64, 1.39] | 0.92 [0.64, 1.31] |
| Two evenings earlier: AUC ratio | 0.90 [0.61, 1.34] | 0.89 [0.62, 1.28] |

| B. Contrast | Reported [95% CI] | Interval [95% CI] |
| --- | --- | --- |
| Current × one evening earlier | 0.88 [0.36, 2.16] | 0.90 [0.40, 2.03] |
| Current × two evenings earlier | 2.32 [1.06, 5.05] | 2.18 [1.08, 4.42] |
| Joint interaction test ($\chi^2$; p) | 4.32; $p = 0.115$ | 4.52; $p = 0.104$ |

The two-evening level contrast adjusts for the intervening evening; the one-evening contrast comes from the one-lag model. Interactions multiply the current bright:dim ratio.

The most negative single pair (−699.7%) had three dim readings of 0.1 pg/mL and three bright readings above 0.5 pg/mL. Its sign remained negative (upper bound −59.9%), but it had no finite lower bound as the dim AUC approached zero. This occurred for 10 of 225 pairs. Among the 93 pairs without low readings, the minimum was −63.1%.

***Table S5***

**Chamber and personal light measurements.** Twelve ceiling-mounted LEDVANCE luminaires in three rows lit the 10-m$^2$ chamber (ceiling height 3.5 m; windows covered, entry curtained). Participants kept the same sofa or armchair seat. Screens used night mode and minimum brightness, with filters on personal devices; participants wore goggles on bathroom breaks. We measured chamber lighting in the plane of the eyes at the seating positions with a JETI spectraval 15x1. Neck values are pooled minute medians from ActLumus lanyards during the 90-minute interval; scheduled evenings include all nine completers.

| Measure | Dim | Bright |
| --- | --- | --- |
| Target photopic illuminance (lx) | 10 | 1,000 |
| Eye plane: photopic range (lx) | 8.3–10.9 | 796–886 |
| Eye plane: melanopic EDI range (lx) | 6.44–8.46 | 631–697 |
| Neck: median photopic illuminance (lx) | 7.91 | 827.16 |
| Neck: median melanopic EDI (lx) | 6.02 | 682.80 |
| Neck: participants with readings | 7 | 7 |
| Neck: observed / scheduled evenings | 39 / 50 | 35 / 45 |
| Neck: recorded minutes | 3510 | 3150 |

The nine irradiance spectra (Figure S21) reproduce the reported seating-position illuminances. We calculated melanopic EDI using CIE S 026 with D65 as the reference[14]. A separate January record measured radiance. Following ENLIGHT[15], we report the chamber and neck-worn measurements separately. The JETI exports do not identify individual seats, exact detector angles or the calibration date.

#### ***Key resources table***

| Reagent or resource | Source | Identifier |
| --- | --- | --- |
| Salivary melatonin ELISA | NovoLytiX GmbH, Switzerland | MLTN-96[16] |
| Programmable chamber lighting | LEDVANCE | Ceiling array; see Table S5 |
| Spectroradiometer | JETI | Spectraval 15x1 |
| Personal light logger | ActLumus | Neck-worn logger; device-to-session matching in analysis code |
| Auditory vigilance task | Ambulatory Monitoring | PVT-192 |
| Skin temperature loggers | Thermochron | DS1922L |
| Wrist actigraph | ActiGraph | wGT3X-BT |
| Core-temperature capsule | BodyCAP | eCelsius Performance |
| Glucose sensor | Abbott | FreeStyle Libre 3 / Libre 3 Plus |
| Statistical environment | R 4.5.0 | lme4 2.0-6; clubSandwich 0.7.0; package versions and sources in the accompanying renv.lock |
| Melatonin onset estimation | dlmoR 0.2.0 | Git revision 9ab5c36 in renv.lock[2] |
| Personal-light processing | LightLogR 0.10.3 | Source recorded in renv.lock[5] |
| Participant-level source measurements, laboratory spectra and analysis code | This study | Study data and executable notebooks |
